# A simple novel mathematical model of mathematical phyllotaxis

**DOI:** 10.64898/2026.11.29.769960

**Authors:** Hiroshi Ito, Yutaro Kabata, Shigeki Matsutani, Shousuke Ohmori, Yoshikazu Yamagishi

## Abstract

Phyllotaxis frequently exhibits Fibonacci numbers, yet how the Fibonacci sequence itself is constructed remains unclear. Motivated by macroscopic observations of succulent plants, we propose a simple two-dimensional model of phyllotaxis formulated as a moving-boundary problem. In our model, a repulsive matter obeys the diffusion equation; it springs up continuously at the center and seeps out from each mathematical leaf. Mathematical leaves are generated periodically near the center, move toward regions with less repulsive matter, and grow along its level curves. Neither a divergence angle nor a placement rule is imposed: the leaves interact only through the diffusing field, so that the elder and the younger leaves influence each other mutually and with a delay. Numerical simulations by the front-tracking method show that the leaves form circular rings whose numbers of leaves follow the Fibonacci sequence 1, 1, 2, 3, 5, 8 and then saturate at 3, 5 or 8, and that screw symmetry and parastichies emerge through spontaneous symmetry breaking, as observed in succulents. Representing the results by circular-arc diagrams and a box-ball system, we show that the transitions between the rings realize the GL(2, ℤ) action underlying the recursion of the Fibonacci numbers. A comparison with the parabolic spiral lattice of Vogel shows that, inside a certain radius, the leaves follow the same order as the lattice, which reflects the rational approximation of the golden angle, and deviate from it outside owing to the saturation. Our model thus provides a field-based mechanism by which the Fibonacci sequence is constructed.

## 1. Introduction

The study of phyllotaxis has a long history. A brief overview of this history is provided in [GDD]. According to [GDD], the first clear insights into the positioning of primordia in peripheral regions were provided by Wilhelm Hofmeister’s research. He found that the position of new primordia is determined by the positions of pre-existing primordia, as though their presence at the periphery of the meristem inhibited the formation of new primordia in their close vicinity. This empirical principle, now commonly referred to as Hofmeister’s rule, states that new primordia tend to arise at positions as far as possible from pre-existing primordia. It is known that phyllotaxis is established at the microscopic level through the organogenesis activity of the shoot apical meristem (SAM) and can often be traced back to the initiation of cotyledon formation in the embryo. It is known from microscopic observations [RMK] that leaf and flower primordia form exclusively in the peripheral regions of the meristem. Once formed, these primordia slowly migrate away from the meristem and eventually differentiate into various lateral organs of the plant. Subsequently, through various types of excision experiments and observations, it has been confirmed that older primordia exert an inhibitory effect on the formation of new primordia [RMK, ACCMS].

Since a molecular mechanism underlying Hofmeister’s rule was proposed about two decades ago, substantial progress has been made toward understanding how the characteristic arrangements of lateral organs in plants, known as phyllotaxis, emerge. Much of this progress has come from studies of the model plant *Arabidopsis thaliana*. At the molecular level, Hofmeister’s rule can be interpreted as if pre-existing primordia generate an inhibitory influence that suppresses the initiation of new primordia in their immediate vicinity. Recent studies in *Arabidopsis* have shown that this inhibition can be realized through local depletion of the plant hormone auxin.

The key molecular players in this process are auxin and the auxin efflux transporter PIN1. In the shoot apical meristem of *Arabidopsis*, the polar localization of PIN1 in the plasma membrane determines the direction of auxin transport between cells, thereby redistributing auxin across the tissue. As auxin is transported toward sites where new primordia are initiated, the surrounding regions become depleted of auxin, making them unfavorable for the initiation of additional primordia. In this way, auxin depletion provides a molecular realization of the inhibitory effect implicit in Hofmeister’s rule.

Importantly, auxin transport is coupled to tissue mechanics. The polarity of PIN1 is influenced by mechanical stress in the tissue, whereas the mechanical stress itself is altered by auxin-dependent growth. These interactions form a feedback loop among auxin distribution, PIN1 polarity, mechanical stress, and tissue growth. Through this feedback, auxin is continuously redistributed and depleted from regions surrounding developing primordia, helping to prevent new primordia from forming too close to pre-existing ones and thereby contributing to the regular spatial organization of phyllotaxis.

Following these microscopic observations, mathematical models have been proposed to explain the generation of phyllotaxis [DC1, DC2, DC3, DC4, GDD, DG, YoS1, YoS2]. Yonekura and Sugiyama proposed a mathematical model to solve the genuine puzzle of spiromonostichy and reproduced spiromonostichy by computer simulation [YoS2].

Further, based on the early study by Schwendener [Sc], mathematical investigations of phyllotaxis have been carried out [L, SY, YaS1, USY].

While these explanations provide convincing examples of self-organization, we believe that a clear answer has yet to be given to the question, “Why do Fibonacci numbers appear so robustly?” In other words, the mechanism by which a discrete numerical pattern emerges from an underlying continuous developmental process has not been sufficiently explained. For example, in the phyllotaxis of *Picea* sp., primordia can be observed to emerge around the central region of the SAM in numbers related to the Fibonacci sequence. This raises the question of what role the central zone of the SAM, which contains relatively undifferentiated cells, plays in establishing such discrete patterns.

Recent studies of *Arabidopsis thaliana* have revealed that organ initiation at the SAM is regulated by the spatial distribution of auxin and by the polar localization of the auxin efflux carrier PIN1. PIN1-dependent auxin transport generates localized auxin maxima in the peripheral region surrounding the central zone, where new primordia are specified [DUZS]. Moreover, the establishment and redistribution of these auxin maxima involve feedback among auxin-dependent growth, mechanical stresses in the tissue, and PIN1 polarity [GCLVxx]. Thus, phyllotactic patterning in *Arabidopsis* is not determined solely by a static spatial rule but emerges from a complex spatiotemporal process involving auxin transport, tissue growth, and cellular differentiation.

In 2021, Zhang et al. visualized the initiation of the first bract primordia in gerbera flower heads by the auxin reporter DR5rev:3xVENUS-N7 and found that, in most heads, the number of primordia near the rim of the head is a Fibonacci number [ZCOxx]. They also found that the gaps between neighboring primordia take only two sizes, long (L) and short (S), and that a new primordium is inserted into a long gap and is displaced laterally toward its older neighbor. From images of different heads, they reconstructed the progression of the gaps as the rules L → L + S and S → L, and showed by a model on a growing circle, in which the lateral displacement is imposed, that the number of primordia then follows the Fibonacci numbers [ZCOxx]; a concise illustration is given in [ZE, Fig. 3(e)]. In this explanation, the bimodal gaps and the lateral displacement are taken from the observations, and the reason why the long gaps exist in the required number is not derived from a more fundamental mechanism. Nevertheless, we consider the more fundamental question—”Why do plants robustly generate a divergence angle of approximately 137.5^°^, which is related to the golden ratio?”—to remain unresolved.

On the other hand, in the context of tiling, Levitov, for example, has demonstrated that by introducing an energy defined by the Euclidean distance for soft lattices, the principle of maximum parameter can be derived from the symmetry of the modular group GL(2, ℤ) [L] (see (4.4)). However, the meaning of this energy has not yet been clearly established. In fact, generalized Archimedean spirals are described by the modular group GL(2, ℤ) and present a mathematically elegant theory. It is also known that parabolic spiral lattices defined by the golden ratio possess extremely natural properties, such as: 1) the cells are nearly square, 2) the cell area is nearly constant, and 3) the cells are robustly defined. It has been mathematically demonstrated that their characteristics can be expressed in terms of a certain kind of minimality [SY, USY, YaS1].

However, this does not mean that generalized Archimedean spirals other than those based on the golden ratio cannot be defined. Furthermore, even in the golden ratio parabolic spiral, it has been mathematically proven that, depending on the radius size, parastichy numbers based on different Fibonacci numbers appear, and grain boundaries form. This means that if a parabolic spiral is selected from the perspective of close-packed arrangement, even a parastichy number of (5,8), for example, will become (8,13) as the size increases, which does not reflect actual leaf arrangement. Furthermore, the physical or biological significance of Levitov’s energy has not been clearly established, nor has a robust principle been established that precludes the selection of angles other than the golden ratio.

In fact, Golé, Dumais and Douady mathematically proposed a disk-stacking model that follows certain rules and, corresponding to a parabolic spiral, demonstrated through simulation how Fibonacci numbers are formed while varying the parastichy number in [GDD]. However, the robustness of the Fibonacci numbers has not been established, and since various modes exist, they proposed the concept of the quasi-parastichy number (*m, m* + 1). In other words, even following the model in [DC1, DC2, DC3], the question “How do Fibonacci numbers emerge robustly?” has not been answered based on microscopic observations and the global, number-theoretic properties of the lattice. Smith, Kuhlemeier and Prusinkiewicz improved such a mechanism and the diffusion computation of Veen and Lindenmayer [VL] to explain various phyllotactic patterns by using the diffusion of a chemical inhibitor [SKP].

The motivation for this work stemmed from the realization that, as shown in Figure 1, when observing succulent plants macroscopically, one may interpret that the Fibonacci sequence itself appears, not merely the Fibonacci numbers. As mentioned above, numerous studies have addressed the question of how one of the Fibonacci numbers is selected based on planar tiling and simple rules resulting from the properties of plants. However, as far as we know, there have been no studies in which the Fibonacci sequence in phyllotaxis is constructed from a continuous model; the progression observed by Zhang et al. [ZCOxx] was described by discrete rules for the gaps between primordia, as mentioned above. Although the initial terms of the sequence appeared as the parastichy numbers in the disk-stacking model in [GDD], this did not explain why the Fibonacci sequence appeared so robustly.

**Figure 1.**
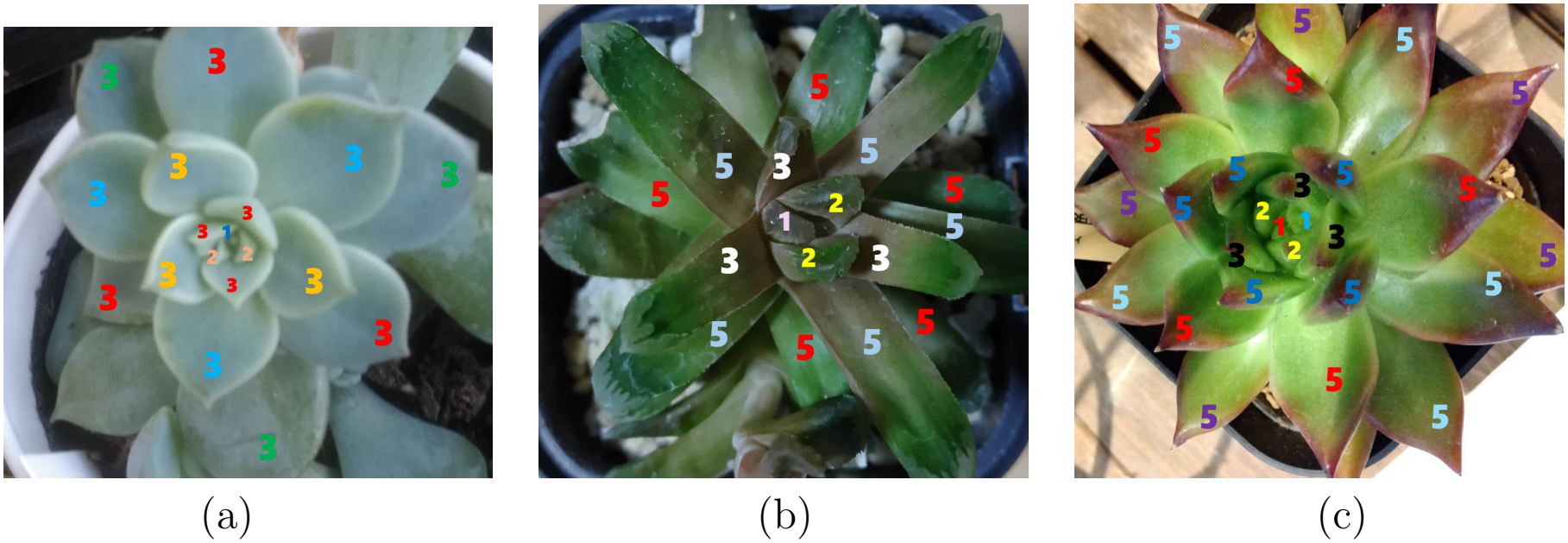
Succulent plants with phyllotaxis based on the Fibonacci sequence: They appear to have final Fibonacci numbers: (a) is a 3-leaf case, and (b) and (c) are 5-leaf cases. We add the same number with the same letter to the leaves belonging to the same circular ring according to our interpretation of the configuration.

In this paper, moving away from the aforementioned real-world phenomenon, we study a mechanism by which the Fibonacci sequence arises from a continuous mathematical model and saturates to one of the Fibonacci numbers as a thought experiment. We believe this may be related to the observations reported by Zhang et al. [ZCOxx, ZE]; the relation and the essential difference are discussed in Section 5.

In other words, we will not claim that our model directly corresponds to real phyllotaxis, which has been studied, but we will claim that by following our model, we can robustly reproduce the Fibonacci sequence, which saturates at one of the Fibonacci numbers in mathematical phyllotaxis, and our numerical results reproduce the characteristics of succulent phyllotaxis observed macroscopically.

The mathematical background we consider is a group action. The Fibonacci sequence is described by the action of GL(2, ℤ) as shown in Subsection 4.3. If the phyllotaxis of succulents in Figure 1 can be regarded as the Fibonacci sequence, there exists the action of GL(2, ℤ) in succulents.

This study provides a continuous mathematical model that demonstrates a mechanism inducing the group action of GL(2, ℤ), which is embedded in the construction of phyllotaxis. This mechanism results in the formation of the Fibonacci sequence, saturating and producing certain Fibonacci numbers. Since this line of thinking differs from conventional research approaches, the purpose of this study is to demonstrate its mathematical feasibility as a thought experiment.

As we will demonstrate below, our model appears to replicate the phyllotaxis of succulents, as shown in Figure 1.

Therefore, we can hypothesize that a similar mechanism is inherent in succulent phyllotaxis. Further, we believe it is impossible to rule out the possibility that a phenomenon similar to that in our model is occurring within the internal structure even of the aforementioned plant.

On the other hand, it is known that the problem of the arrangement of figures can be reduced to the action of SL(2, ℤ) on the complex upper half-plane by Schwendener [Sc] and his contemporaries Klein, Poincaré, and Schwarz [G, KF]. This theory is based on Gauss’s theory of hypergeometric functions. At the same time, GL(2, ℤ) is connected to the approximation of irrational numbers using continued fractions, and thus links to the number theory of so-called quadratic fields and Euclid’s algorithm.

In other words, we consider that phyllotaxis should be regarded as a system in which the action of GL(2, ℤ) manifests itself in nature as mentioned above. It is difficult to create one of the Fibonacci numbers without the Fibonacci sequence from such a mathematical viewpoint.

These prototypes of GL(2, ℤ) were discussed in Gauss’s 1801 work “Disquisitiones Arithmeticae” [G1]. On the other hand, Gauss applied the Gaussian brackets, which he derived in [G1] to express Euclid’s algorithm, to optics, thereby establishing Gaussian optics (see Appendix). In modern terms, this amounts to extending SL(2, ℤ) to SL(2, ℝ) and applying it to optics. Optics served as the prototype for Hamiltonian dynamical systems, and Gauss realized that the complementary relationship between quotient and remainder in Euclid’s algorithm corresponds to the complementary relationship between position and momentum in dynamical systems in the real world.

In other words, when representing real-world systems, Gauss first clearly understood the action of the group and the objects upon which it acts, and then expressed the phenomena in the most appropriate terms. We should recognize his approach as a prototype for representing real-world systems in terms of GL(2, ℤ). This perspective, however, has not previously been adopted in studies of phyllotaxis.

We considered that, in phyllotaxis governed by GL(2, ℤ), a mathematical model is needed to construct the system on which GL(2, ℤ) acts from a continuous model as mentioned in Section 4. The thought behind our model is that *since group action is defined only in terms of complementary quantities via Gauss’s vision (Appendix), we realize such complementary quantities in a continuous model*.

In doing so, we performed the following modeling while considering complementary objects corresponding to quotients and remainders, as well as position and momentum in dynamical systems.

Furthermore, we considered it essential that, in order for the discretized objects to be linked to number theory, they be treated as individual, disconnected differential-geometric objects, rather than simply being viewed as bifurcation phenomena of a system of partial differential equations involving only continuous variables.

In this paper, we propose a mathematical model in which the Fibonacci sequence appears robustly, even though we will not consider whether it is related to a real phenomenon or not. Although we introduce mathematical leaves and diffusing substances below, these are not directly related to leaf primordia or auxin.

The objective of this paper is to demonstrate that, according to this model, the action of GL(2, ℤ) can be extracted from continuous physical phenomena. Therefore, we have kept the model as simple as possible, rather than making it complex.

In Section 2, we present a simple and novel two-dimensional mathematical model of phyllotaxis that generates the Fibonacci sequence. Our model consists of repulsive matter obeying the diffusion equation, as well as mathematical leaves generated within a certain time interval at points near the origin.

Smith, Kuhlemeier and Prusinkiewicz [SKP] replaced the diffusion by explicit functions of the distances from the primordia and of their ages, and Veen and Lindenmayer [VL] computed the diffusion iteratively on a cellular cylinder in a quasi-steady state with leaves as fixed sources; in contrast, we numerically solve the diffusion equation coupled with mathematical leaves that move and deform according to the field. Coupling a diffusion field to a tissue boundary whose motion depends on that field leads to a well-known moving-boundary problem; see, e.g., [C]. In biology, such problems have been most extensively studied in the context of tumor growth. This research has been conducted both analytically [FR] and through nonlinear simulations that explicitly track the boundary and demonstrate how complex shapes emerge from the coupling, including morphological instabilities and invasive fingering [CLN]. Numerically, explicit tracking of an interface represented as a polygon advancing along its local normal, the front-tracking approach, has been developed in semiconductor process simulation [ONNO], multiphase flow [UT] and solidification [JT], and its coupling with bulk diffusion has been formulated rigorously [BGN].

In this paper, we formulate a mathematical model of phyllotaxis as a moving-boundary problem in which each mathematical leaf acts as a source region of the diffusing repulsive matter, and its polygonal boundary moves and grows according to the local concentration field. This allows leaf arrangement and leaf shape and growth to be treated within a single framework. Unlike the previous models, in which the interaction is a rule between neighbors, a contact force, or an inhibition determined by the present configuration of the primordia, the mathematical leaves in our model interact through a field with its own dynamics: each mathematical leaf both produces the field and responds to it, so that the elder and the younger mathematical leaves interact mutually with a delay (Section 5). Then, the mathematical leaves and repulsive matter are complementary, generating the other two complementary pairs. One pair exhibits saturated Fibonacci sequences, (*r*_*i*_)_*i*=1,2,3,…_, i.e., *r*_*i*_ = *r*_*i*−1_ + *r*_*i*−2_ for *N* ≥ *i* > 2, and *r*_*j*_ = *r*_*N*_ for *j* ≥ *N*, e.g.,[1,1,2,3,5,5,5,…].

We assume that the exchange of information including the geometric configuration of each mathematical leaf (or the interactions between mathematical leaves) occurs via mediating substances. As we consider these substances to be plant hormone secretions, though it is not directly related to auxin, we assume that information spreads by diffusion and follows the diffusion equation; this repulsive matter might be interpreted as the degree of depletion of the plant hormone. In any case, a series of analyses will be conducted—as a thought experiment—using a mathematical model that has the potential to reflect reality.

We assume that the repulsive matter springs up continuously at the center and seeps out from each mathematical leaf. Each mathematical leaf moves toward areas with less repulsive matter and grows larger in the direction of the equal strength of the repulsive matter. This means that every mathematical leaf is influenced by the other mathematical leaves. In other words, in our model, all mathematical leaves determine their current position, direction of movement, and speed while being influenced by other mathematical leaves through the concentration of the repulsive matter. This differs from the well-known Douady-Couder model [DC1]. (However, the idea of our model comes from that model; thus, our model can also be interpreted as a revised version of the Douady-Couder model because our model incorporates it by specializing parameters, as mentioned in Subsection 3.5.)

Section 3 demonstrates the implementation of the mathematical model in a numerical simulator and presents the numerical results. We created a computer simulator based on the model and demonstrated numerical simulations that generated the first six terms of the Fibonacci sequence.

In the implementation, we have defined many parameters as shown in Table 1. Although none of these parameters seems to have a significant effect on the essential mechanism, this paper does not address their parameter dependence in detail; their meanings are described in Section 3. The arrangement of the mathematical leaves in the peripheral region, however, depends on the parameters to some extent, as discussed in Subsubsection 3.2.2.

**Table 1.** Parameters for the computations; “5-leaf (alt.)” denotes the alternative 5-leaf case in Subsubsection 3.2.2.

| parameters | 5-leaf | 5-leaf (alt.) | 3-leaf | 8-leaf | 7-leaf |
|---|---|---|---|---|---|
| *ε*<sub>s</sub> | 0.1 | 0.2 | 0.3 | 0.1 | 0.2 |
| *ε*<sub>g</sub> | 0.4 | 0.3 | 0.45 | 0.4 | 0.5 |
| *r*<sub>init</sub> | 0.3 | 0.4 | 0.5 | 0.3 | 0.3 |
| *v*<sub>c,0</sub> | 0.00004 | 0.0075 | 0.03 | 0.00004 | 0.008 |
| *a*<sub>1</sub> | 1.75 | 0.00 | 0.00 | 1.75 | 0.00 |
| *r*<sub>e</sub> | 0.2 | 0.4 | 0.11 | 0.2 | 0.6 |
| *b*<sub>e,0</sub> | 0.0012 | 0.001 | 0.019 | 0.0012 | 0.001 |
| *b*<sub>e,1</sub> | 0.00015 | 0.0015 | 0.019 | 0.00015 | 0.002 |
| *b*<sub>e,2</sub> | 0.00001 | 0.00013 | 0.00 | 0.00001 | 0.0001 |
| *b*<sub>g,1</sub> | 0.0 | 0.0 | 0.0 | 0.0 | 0.0 |
| *μ* | 0.1 | 0.1 | 0.1 | 0.1 | 0.1 |
| *q*<sub>0</sub> | 100.0 | 40.0 | 90.0 | 100.0 | 30.0 |
| *q*<sub>init</sub> | 21.0 | 10.0 | 24.0 | 16.8 | 8.75 |
| *q*<sub>final</sub> | 5.25 | 1.0 | 2.0 | 5.25 | 2.8 |
| *t*<sub>0</sub> | 12.18 | 5.0 | 1.82 | 12.18 | 4.088 |
| *t*<sub>1</sub> | 49.59 | 20.0 | 7.41 | 49.59 | 16.644 |
| *t*<sub>birth</sub> | 2.0 | 20.0 | 40.0 | 2.0 | 2.0 |
| *N*<sub>*l*</sub> | 50 | 16 | 16 | 50 | 16 |
| *N*<sub>g</sub> | 30 | 30 | 30 | 30 | 30 |
| *r*<sub>disj</sub> | 0.3 | 0.3 | 0.8 | 0.3 | 0.3 |

By the numerical computation, we have shown that the appearance of Fibonacci numbers is determined by a simple model that governs the mechanism by which the Fibonacci sequence is constructed. Due to this mechanism, Fibonacci numbers with parastichy (*r*_*N*_, *r*_*N*−1_) robustly appear in mathematical phyllotaxis without relying on a priori knowledge of the golden ratio.

Section 3 shows the results of our numerical computations based on these models. We demonstrate that our models produce the initial terms of the Fibonacci sequence, and that, depending on the parameters, the number of leaves saturates at one of the Fibonacci numbers, 5, 3 or 8, under certain conditions. They are described in Subsections 3.2, 3.3 and 3.4; Subsubsection 3.2.2 shows that the 5-leaf case is also obtained with a quite different parameter set. In Subsubsection 3.2.1, we also show how parastichy (5,3) appears in our model as a result of the action of GL(2, ℤ). Similarly, we observed the parastichies (3, 2) and (8, 5). Under the conditions, the arrangement of leaves is dynamically determined. They approximately form circles whose center is the origin, and the complementary relationship between two circles appears. On the other hand, such a mechanism is suppressed under a certain condition as mentioned in Subsection 3.5. In such a case, the arrangement of leaves is basically determined by the initial states. Then, we reproduce the Douady-Couder experiment in our model [DC1]. Then the parastichy is given by (7, 6), which differs from the Fibonacci numbers. This shows that our model can also be interpreted as a revised version of the Douady-Couder model.

Section 4 provides discrete geometric interpretations of our numerical results using the box-ball model and GL(2, ℤ) action. In Subsection 4.4, we compare the arrangements of the mathematical leaves with the parabolic spiral of Vogel [Vo], and show that, inside a certain radius, they have the same order as the parabolic spiral, which reflects the rational approximation of the golden angle by the GL(2, ℤ) action, whereas outside it they deviate from it due to the saturation of the Fibonacci sequence. Since the Fibonacci sequence is a number-theoretic object, the result should be interpreted from a number-theoretic viewpoint. In other words, we discretize the result from such a viewpoint, as in Subsection 4.1. We express the results of our continuous model in terms of the discrete circular-arc diagrams. To do so, we introduce a concept of the approximating covering whose degree is evaluated by the covering rate *ρ*_a_. The mathematical leaves are generated and moved in order to increase the value of the covering rate. If the ratio of the density is less than a certain value, a transition related to the Fibonacci sequence occurs, i.e., *f*_*n*+1_ = *f*_*n*_ + *f*_*n*−1_, that is, as the action of GL(2, ℤ). There we show what is the complementary relationship in our system. Subsection 4.2 provides a simpler model in terms of the box-ball system since it is well-known that the box-ball system describes angiogenesis [MYMKT], which is similar to our mathematical model. Then, it turns out that our model remains stable even after infinite time. Subsection 4.3 shows the GL(2, ℤ) action and its relation to the Fibonacci sequence. The sequence is saturated. We encounter the saturated Fibonacci sequence, (*r*_*i*_)_*i*=1,2,…_. The saturated Fibonacci sequence can be expressed by the box-ball system as in Subsection 4.2. We explain why the saturated Fibonacci sequence appears by the action of GL(2, ℤ). Section 5 provides a discussion and conclusion of the paper. Since Gauss’s vision is quite important to understand mathematical background of our model, we provide an Appendix, which provides an overview of Gauss’s optics and his GL(2, ℤ) action.

## 2. Mathematical Model

In this section, we present a simple mathematical model of phyllotaxis. Our model is purely mathematical. It should be noted that the repulsive matter and mathematical leaves are mathematical constructs. They are not directly related to auxin or primordia. Nevertheless, we believe this model demonstrates certain aspects of real phyllotaxis because it generates Fibonacci numbers robustly in a very simple manner without relying on a priori knowledge of the golden ratio.

We consider real two-dimensional space ℝ^2^ with an origin *O*.

We explain our model illustrated in Figure 2 (c). Let us consider a repulsive matter field *ψ* : ℝ^2^ ×ℝ_≥0_ → ℝ as the time development problem. As mentioned in Introduction, we implicitly assume that the repulsive matter represents plant hormone secretions, which obey a diffusion equation. *ψ* represents the density of the repulsive matter, which obeys the diffusion equation,

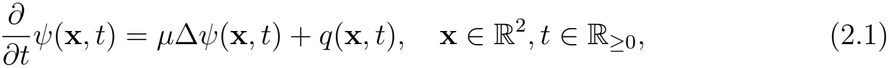

**Figure 2.**
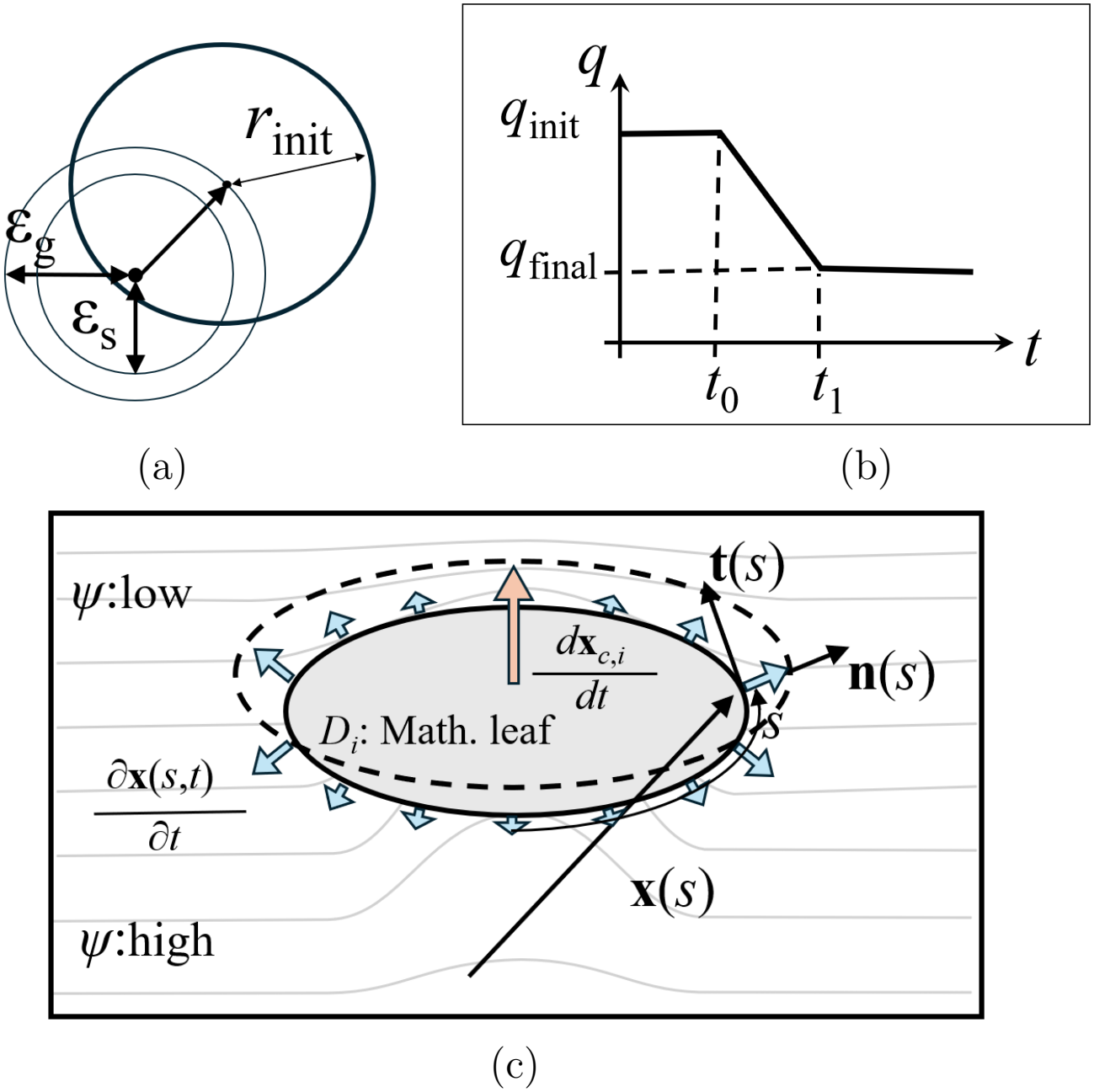
Our mathematical models: (a): generation of mathematical leaves, (b): *q*_l_, and (c): the dynamics of the mathematical leaf *D*_*i*_

**Figure 3.**
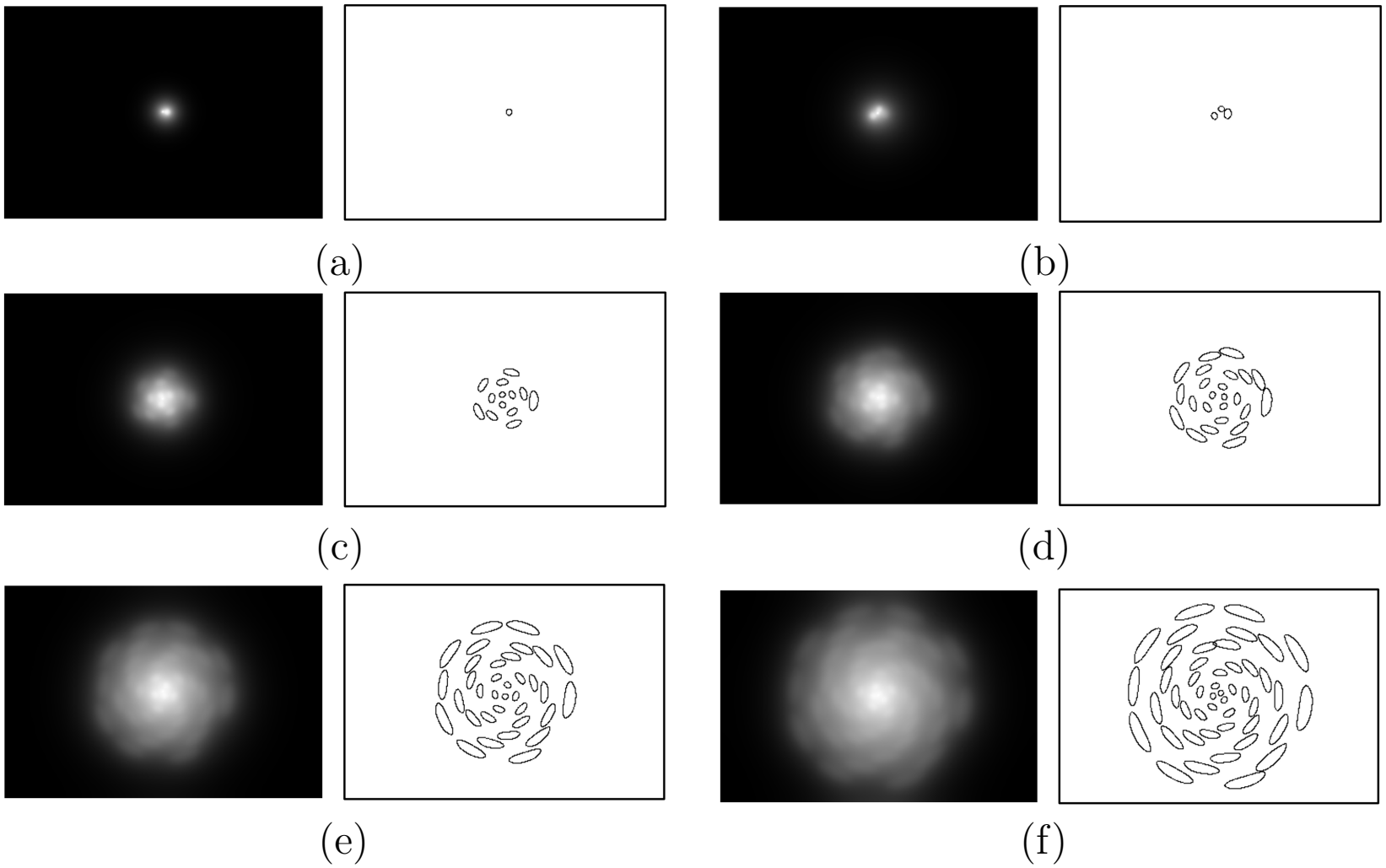
Numerical computation results of a 5-leaf case. (a):*t* = 20, (b):*t* = 80, (c):*t* = 140, (d):*t* = 200, (e):*t* = 260, (f):*t* = 320. The grayscale expression of the repulsive matter field *ψ* is displayed on the left-hand side after normalization of the maximum value. White corresponds to the maximum value, while black corresponds to the zero value of *ψ*. The configurations of the mathematical leaves are displayed on the right-hand side.

where *q*(**x**, *t*) is the source of the repulsive matter, *µ* is the diffusion constant.

We introduce a spring spot *R*_0_ := {**x** ∈ ℝ^2^| |**x**| ≤ *ε*_s_} around the origin, and Δ is the Laplacian.

We further introduce the mathematical leaves *D*_*i*_, (*i* = 1, 2, …), where *D*_*i*_ is a connected disk obeying the following rules:

1. The births of the mathematical leaves start at *t*_birth_; before that, only the repulsive matter from the center diffuses.
2. *D*_*i*_ is generated at the point on the circle *C*_g_ := {**x** ∈ ℝ^2^ | |**x**| = *ε*_g_}, (*ε*_s_ *< ε*_g_) such that the value of *ψ* is the smallest on the circle, provided that *D*_*i*_ is disjoint from all *D*_*j*_, (*j* = 1, 2, …, *i −*1). The circles are illustrated in Figure 2 (a). The initial radius of *D*_*i*_ is *r*_init_. Let the generation time of *D*_*i*_ be *t*_*i*_.
3. The center of gravity **x**_c,*i*_ of *D*_*i*_ moves in the direction

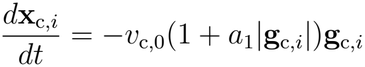

where

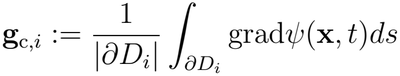

and *s* is the arclength of the boundary *∂D*_*i*_ of the *i*-th mathematical leaf *D*_*i*_. Here |*∂D*_*i*_| is the arclength of *∂D*_*i*_.
4. Letting **x**(*s*) denote a point on the boundary *∂D*_*i*_ of the *i*-th mathematical leaf *D*_*i*_, the boundary is extended in the normal direction as

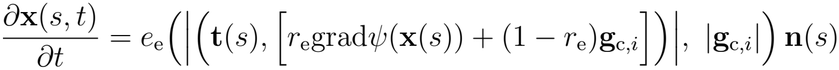

where **t** and **n** are the unit tangent and unit normal vectors at **x**(*s*) in *∂D*_*i*_ respectively, and

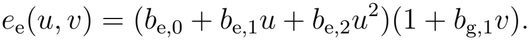

Each mathematical leaf moves toward areas with less repulsive matter and grows larger in the direction of the equal strength of the repulsive matter.
5. *D*_*i*_ is also the source of the repulsive matter.

The source term is given by

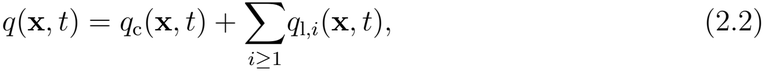

where

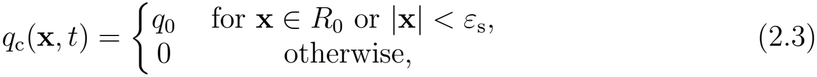

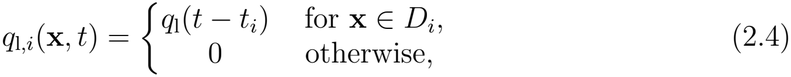

where *q*_l_(*t*) is illustrated in Figure 2 (b), i.e.,

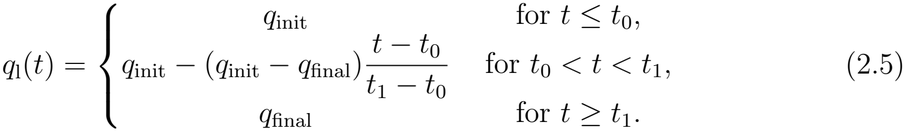

The source strength of each mathematical leaf thus changes from *q*_init_ to *q*_final_ linearly with respect to its age *t− t*_*i*_. A decrease of the inhibiting effect of primordia with their age was also employed by Smith, Kuhlemeier and Prusinkiewicz [SKP].

In contrast to tumor growth models, in which the growing region acts as a sink of nutrient [FR, CLN], each mathematical leaf here acts as a source of the diffusing substance. The diffusion equation is solved over the whole domain, with the source term supported on the leaf regions, rather than with boundary conditions imposed on the moving boundary as in the classical Stefan problem.

## 3. Numerical simulation

### 3.1. Numerical modelling

To evaluate the above model, we will numerically compute it by discretizing the parts. We use the finite volume method, which is a kind of finite difference method, to evaluate the solution of the diffusion equation (2.1) by the *N*_*x*_ ×*N*_*y*_ lattice [LV]: *N*_*x*_ = 360, *N*_*y*_ = 240, and we let *δx* = *δy* = 0.1 as the length of each numerical cell. The region is given by [ −18.0, 18.0) × [ −12.0, 12.0) with the periodic boundary condition. The mathematical leaves *D*_*i*_ are represented by the *N*_*l*_-polygons [Se]. The initial *N*_*l*_ ranges from 16 to 50 (Table 1), but we reconstruct the shapes to preserve the length of the edges of the polygon in the computation.

The mathematical leaves are represented by polygons as in the front-tracking approach [ONNO, JT, BGN]. The generated mathematical leaves are circles (*N*_*l*_-regular polygons). At each time step, the polygons are reshaped so that each segment is roughly the same length as a segment of the initial regular polygon. Since the edges thus have nearly equal lengths, the arclength integral defining **g**_c,*i*_ in Rule 3 is evaluated as the simple average of grad*ψ* at the midpoints of the edges. Further, the circle *C*_g_ of radius *ε*_g_ is also represented by an *N*_g_-regular polygon. The diffusion equation is solved numerically using the finite volume method with the time step *δt* = 0.02. Since we use the explicit method for the time evolution in the diffusion computation, we computed the time evolution of mathematical leaves once every ten time steps of the diffusion computation.

To implement Rule 2, since *ψ* is rotationally symmetric before the first mathematical leaf is generated, we place the first one at (*ε*_g_, 0). A new mathematical leaf is then generated only if the most recently generated mathematical leaf has moved away from the center so that the minimum distance of its boundary from the origin is greater than the parameter *r*_disj_, and if the new mathematical leaf does not overlap the existing ones on the grid.

Table 1 shows the parameters that we employed in the computations.

Although Table 1 shows the precise parameters that we employed, the computational results that we present below are not sensitive to these parameters as far as the essential mechanism is concerned, i.e., the circularization near the center and the transitions generating the Fibonacci sequence (Subsubsection 3.2.2). Since the present model does not include excluded-volume effects between mathematical leaves, the arrangement in the peripheral region is more sensitive to the parameters, in particular to the time dependence (2.5) of the source term. As shown below, we encounter the Fibonacci sequence, which can be easily reproduced using parameters different from those in Table 1.

Each parameter has a specific meaning, as follows:

1. the effect of the repulsive matter causing mathematical leaves to avoid one another,
2. the effect of mathematical leaves moving non-linearly into empty spaces in response to the presence or absence of the repulsive matter,
3. the degree of repulsive matter from the mathematical leaves and the center source,
4. the shapes of the mathematical leaves and growth speed,
5. the degree to which these effects influence movement speed from the center to the periphery, and
6. the characteristics of the initial configuration during mathematical leaf generation.

We deliberately selected the above parameters, taking these factors into account, to achieve the following results. However, these parameters have scaling freedom and long-term research is necessary to elucidate the intrinsic dimensions of the parameter space and its phase diagram. In this paper, therefore, we will only describe the results for these parameters without delving deeply into these details. First, we will present an overview of the system. In our dynamical system, we note that there are characteristic time intervals, such as the average interval for generating mathematical leaves. We also have corresponding characteristic lengths: 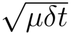 as the diffusion length, *v*_ag_*δt* through the average of the velocity *v*_ag_ of the mathematical leaves (which depends on the gradient of the repulsive matter), and *u*_ag_*δt* through the average of the growth velocity *u*_ag_ of the mathematical leaves (which depends on the gradient of the repulsive matter).

Our aim is to present a model of the mechanism that generates the Fibonacci sequence itself, rather than the Fibonacci numbers. We state that due to this mechanism, phyllotaxis realizes the Fibonacci numbers by following the rules in Section 2. The numerical implications and computations in Section 3 support our main statement.

### 3.2. Numerical result of a 5-leaf case

Our model consists of repulsive matter obeying the diffusion equation, as well as mathematical leaves generated within a certain time interval at points near the origin following the rules in Section 2 and the numerical modeling in Subsection 3.1.

Figure 3 shows the results for 5-leaf in Table 1. Due to the repulsive matter, the mathematical leaves move to a certain configuration. Figure 4 displays the distributions of the repulsive matter field *ψ*(**x**, *t*) along the *x*-axis at *y* = 0 (a), and along the *y*-axis at *x* = 0 (b). We find a part of the saturated Fibonacci sequence 2, 3, 5, 5, 5, and the 5 mathematical leaves approximately belong to the same circle, forming a screw-like figure as in Figure 5.

**Figure 4.**
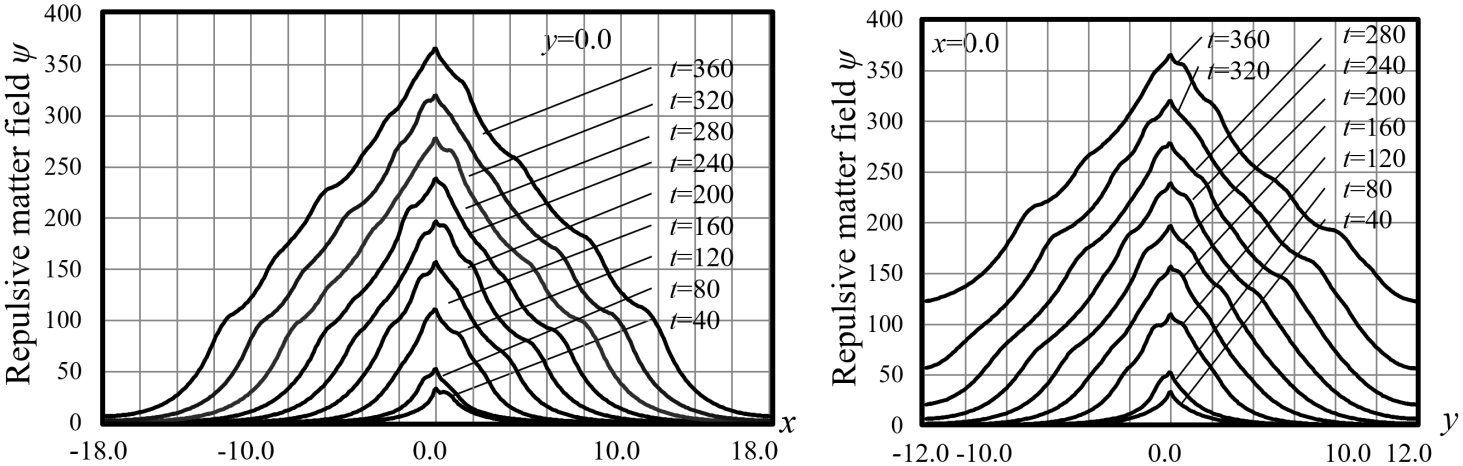
Numerical computation results of a 5-leaf case: Corresponding to Figure 3, they display the distributions of the repulsive matter field *ψ* along the *x*-axis at *y* = 0 (a), and along the *y*-axis at *x* = 0 (b).

**Figure 5.**
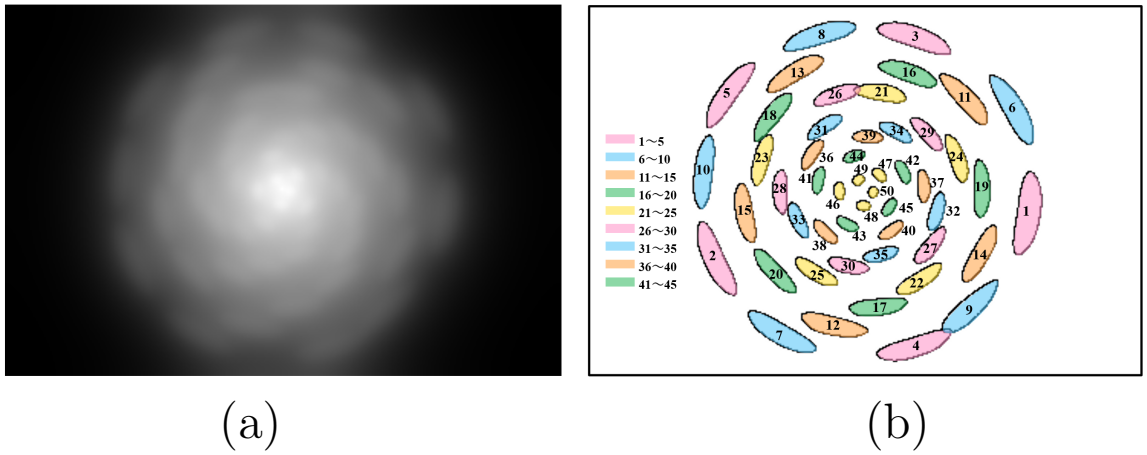
Numerical computation results of a 5-leaf case: density of repulsive matter (a) and mathematical leaves (b) at *t* = 340. The numbers attached to the mathematical leaves indicate the order of their generation.

Following Figure 6, we express the configuration of the mathematical leaves in terms of the discretized geometrical diagram in Figure 14 later.

**Figure 6.**
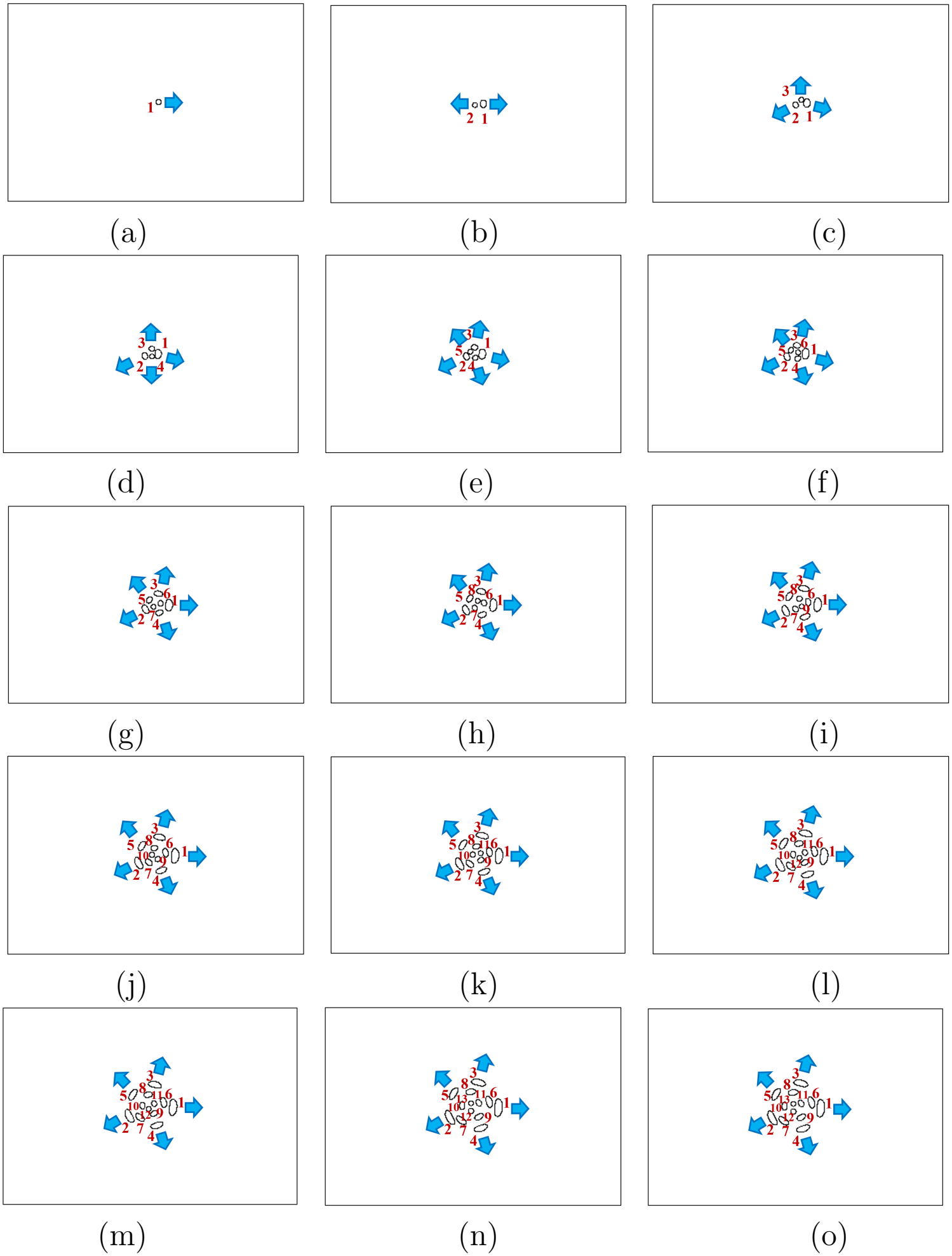
Numerical computation results of a 5-leaf case: We illustrate the configurations of the mathematical leaves at the time the new mathematical leaves are generated. The numbers attached to the mathematical leaves indicate the order of their generation. The numbering is used in the discrete interpretation in Subsection 4.1.

Figure 5 shows the final results of this computation at *t* = 340.

Figure 6 shows the results. We illustrate the configurations of the mathematical leaves at the time the new mathematical leaves are generated. The numbers attached to the mathematical leaves indicate the order of their generation.

1. Figures 3 and 4 show that the repulsive matter gradually spreads from the center because it obeys the diffusion equation. Figures 4 (a) and (b) display the distributions of the repulsive matter field *ψ* along the *x*-axis at *y* = 0, and along the *y*-axis at *x* = 0 respectively. It is noted that the profiles of the repulsive matter field *ψ* at different times are roughly parallel. In our model, the relative values at each area and its gradient are crucial rather than its absolute or global value.
2. The mathematical leaves move toward less repulsive matter, meaning they move away from each other. In particular, as in Figure 6 (c), due to the generation of the third mathematical leaf, the other two mathematical leaves move away from each other. In this model, near the center, newly formed mathematical leaves are influenced by older mathematical leaves that were born earlier in the form of the concentration of the repulsive matter, but at the same time, older mathematical leaves are also influenced by newly formed mathematical leaves. More generally, each mathematical leaf is influenced by both younger and older mathematical leaves, and changes its own position.
3. Figures 3 and 5 lead us to an interpretation that the configuration of the mathematical leaves can be approximated by the configuration of parts on circles. The mathematical leaves approximately form circles depending on their size. The smaller mathematical leaves form the smaller circles. We call the formation of circles “circularization.”
4. If the mathematical leaves do not sufficiently cover the circle, they move to fill the empty space because there is less repulsive matter there and the gradient of the distribution is steep. The mathematical leaves quickly move to fill the space. In other words, these mathematical leaves form a circle through their association because a lack of mathematical leaves indicates a low density of repulsive matter, causing mathematical leaves to move quickly to fill the void in the circle. Thus the circularization occurs.
5. We remark that once a circle is formed, the environments inside and outside it are isolated from one another. In other words, once a circle is formed through the coupling of individual mathematical leaves, the influence of those mathematical leaves becomes dominant both internally and externally. Therefore, neither the influence of the internal geometric arrangement on the outside nor, conversely, the influence of the external geometric arrangement on the inside of the circle constitutes a major factor and can be ignored. We refer to this effect as *confinement by circularization*. We can ignore these influences because of the blurring effect inherent in the diffusion equation and the fact that each mathematical leaf acts as a source of the repulsive matter. In particular, as shown in Figure 6 (g)–(k), a phenomenon essentially equivalent to that observed in Figure 6 (b)–(f) occurs within the circle formed by the five leaves. We should note that this phenomenon did not occur through long-range interactions, but rather through short-range interactions mediated by repulsive matter. If we assume that the mathematical leaves interact through a long-range force described by a mathematical formula, this phenomenon cannot be observed.
6. However, as the mathematical leaves move farther away from the center, the radius increases and gaps appear in the circle formed by the mathematical leaves. These gaps grow larger. (We find that this phenomenon occurs based on the ratio of each mathematical leaf’s growth rate to its outward movement speed.)
7. As we demonstrate in Subsection 4.1, the filling occurs through the mathematical leaves belonging to the two innermost circles. Consequently, we can consider only the influence of the circle formed by the coupling of neighboring mathematical leaves; this is governed by the simple group action of GL(2, ℤ) described in Subsection 4.3, which serves as the mechanism generating the Fibonacci sequence. In other words, this model incorporates the recursive relation *r*_*i*_ = *r*_*i*−1_ + *r*_*i*−2_ (*i* ≤*N* ) as an inherent mechanism.
8. Figures 5 and 6 show that the saturated Fibonacci sequence 1, 1, 2, 3, 5, 5, … with *N* = 5 naturally appears.
9. Due to interaction among the mathematical leaves, symmetry breaks. For example, Figure 6 (c) shows the breaking of mirror symmetry, and (f) shows the breaking of the cyclic symmetry of order three and its transition to that of order five. In our model, this symmetry breaking is what generates the screw-type figure as in Figure 5.
10. As the radius increases, the gradient of the repulsive matter becomes relatively weaker as in Figure 4, and the widths of the mathematical leaves have become sufficiently large. Consequently, the migration of mathematical leaves into the gaps becomes less likely, and the number of mathematical leaves becomes fixed and reaches saturation. In this model, this corresponds to the observed Fibonacci numbers.

#### 3.2.1. Parastichy (5,3)

Further, its parastichy is given by (5, 3), as shown in Figure 7 (a) and (b). The five mathematical leaves on each circular ring consist of a trio and a pair of leaves ; the trios and the pairs are distinguished by colors in Figure 7 (b) and (c). The triple leaves are slightly on the outside circular ring, while the double leaves are slightly on the inside circular ring as in Figure 6 (f) to (g), and (k) to (l). Furthermore, symmetry breaking occurs in their combination.

**Figure 7.**
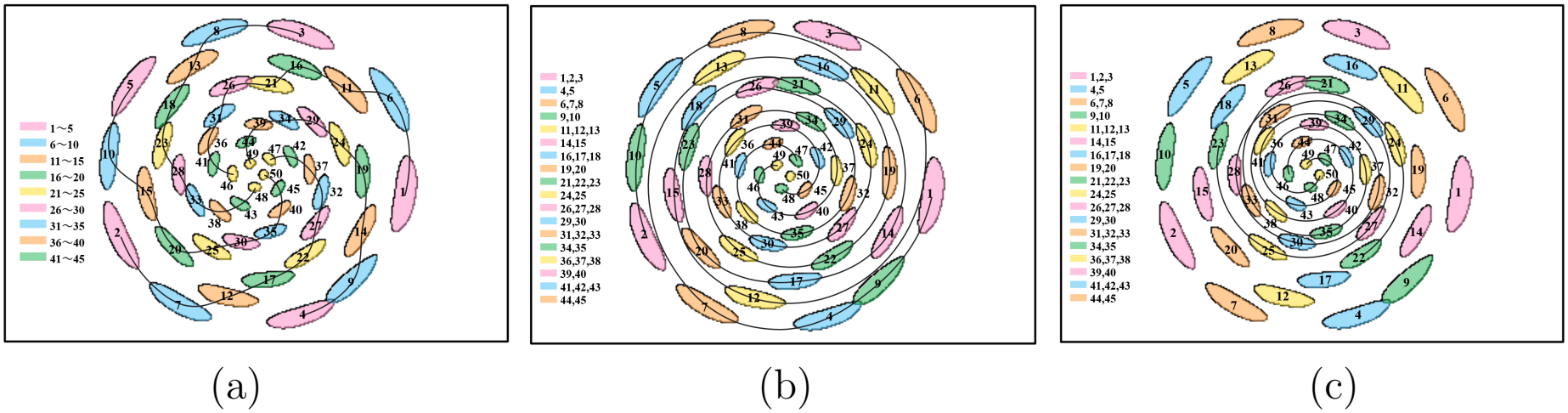
Numerical computation results of a 5-leaf case with parastichy (5, 3) at *t* = 340: (a) five parastichies in the forward direction, (b) three parastichies in the reverse direction, and (c) three parastichies in the forward direction (drawn only partly). Here the forward direction is the winding direction of the five parastichies in (a). In (a), the mathematical leaves are colored in groups of five consecutive generation numbers; in (b) and (c), they are colored so that the leaves coming from the two-leaf circular rings and those coming from the three-leaf circular rings are distinguished.

We will denote these as *t* and *d*; we assume that the *t*’s are identical, as are the *d*’s. There are consequently two possible configurations up to cyclic group action:

(c1) *ttdtd*,

(c2) *tttdd*,

Due to the cyclic group action, *ttdtd* is the same as *tdtdt*; we express this equivalence as *ttdtd* ∼ *tdtdt*; (c1) *ttdtd* ∼ *tdtdt* ∼ *dtdtt* and (c2) *tttdd* ∼ *ttddt* ∼ *tddtt* ∼ *ddttt* ∼ *dtttd*.

As one of these two must be chosen, (c1) must obviously be chosen as in Figure 6 (f) to (g), and (k) to (l). In our computation, (c1) was selected for every circular ring as in Figure 7 (b).

Then the gaps between neighbors *d* and *t* and *t* and *d* are slightly smaller than the gaps between *t* and *t*, and the double leaves *d* are slightly further in than the triple leaves, as shown in Figure 7 (b).

Furthermore, since the configuration of the leaves is arranged so that they avoid each other as mentioned above, there exists a screw sequence of the five forward curves by connecting adjacent mathematical leaves in Figure 7 (a).

Then we will find other screw curves by connecting adjacent mathematical leaves, as shown in Figure 7 (b) or (c). Since their configurations are slightly different, for (c1) case there are two possible classifications: (s1) *t*[*dt*][*td*] or (s2) *t*[*dt*][*dt*] when we draw screw curves. Here we express that [*td*] means *t* and *d* are on a curve. (s1) One has the same screw direction as the five parastichies in Figure 7 (a), but is much more strongly twisted as illustrated in Figure 7 (c). (s2) The other has the opposite direction and is slightly less twisted than (s1).

(s2) looks more natural than (s1), so we chose it, as shown in Figure 7 (b).

This is the reason why parastichy appears in this model. This mechanism is quite simple and applicable to the three and eight mathematical leaf cases in Subsections 3.3 and 3.4, though it is not applicable to the seven mathematical leaf case in Subsection 3.5.

As mentioned later, we state that in our model, the parastichy appears as a result of the action of GL(2, ℤ).

#### 3.2.2. Robustness of the 5-leaf case: an alternative parameter set

To examine the parameter dependence, we also computed a 5-leaf case with a quite different parameter set, which we call the alternative 5-leaf case (5-leaf (alt.) in Table 1). Compared with the 5-leaf case, almost all parameters are different: for example, the velocity *v*_c,0_ is more than one hundred times larger, the nonlinear effect *a*_1_ is absent, the mathematical leaves are generated on a smaller circle *C*_g_ with a larger initial radius *r*_init_, and the source term *q*_l_ of each mathematical leaf decays faster. Figure 8 shows the results at *t* = 200.

**Figure 8.**
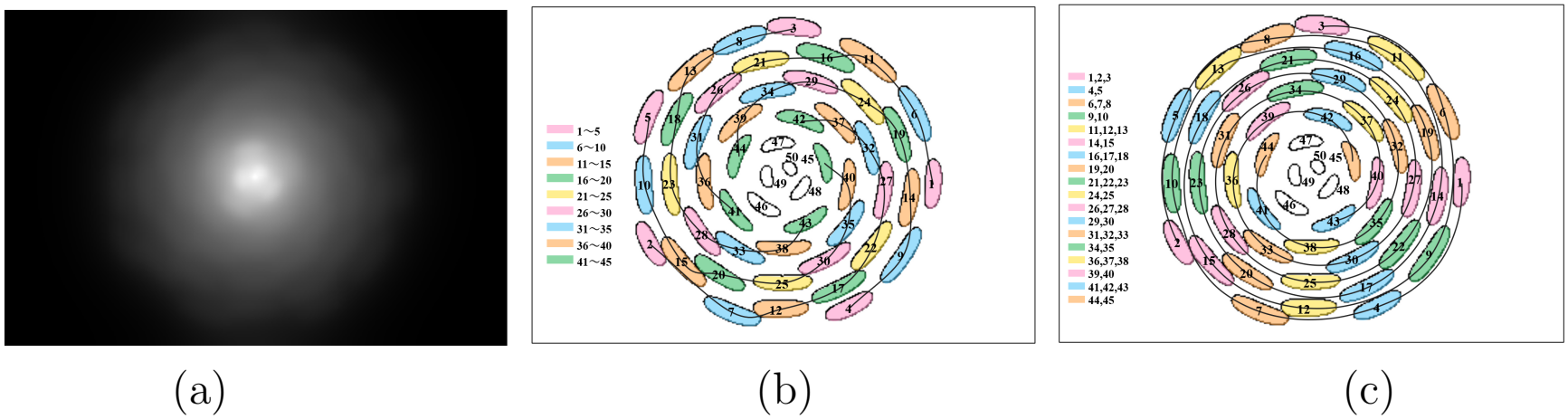
Numerical computation results of the alternative 5-leaf case (5-leaf (alt.) in Table 1) at *t* = 200: (a) density of repulsive matter, (b) five parastichies in the forward direction, and (c) three parastichies in the reverse direction. In (b), the mathematical leaves are colored in groups of five consecutive generation numbers; in (c), they are colored so that the leaves coming from the two-leaf circular rings and those coming from the three-leaf circular rings are distinguished. The numbers attached to the mathematical leaves indicate the order of their generation.

In spite of the different parameters, we again observe the saturated Fibonacci sequence 1, 1, 2, 3, 5, 5, …, the circularization, the decomposition of the five mathematical leaves on each circular ring into a trio and a pair, and the parastichy (5, 3), as in Figure 8. That is, the appearance of the 5-leaf case is relatively robust and depends only weakly on the parameters.

On the other hand, the present model does not include excluded-volume effects between mathematical leaves; the mathematical leaves interact only through the repulsive matter. In the peripheral region, where the mathematical leaves have grown large and the gradient of the repulsive matter is relatively weak, we observed with some parameter values that a younger mathematical leaf overtakes an older one and moves outside it, or that neighboring mathematical leaves overlap. To obtain the well-aligned peripheral arrangements in Figures 5 and 8, we tuned the parameters, in particular the time dependence (2.5) of the source term *q*_l_; a source that decays soon after the generation of each mathematical leaf suppresses such overtaking. Thus the adjustment of the peripheral arrangement depends rather strongly on the parameters. We also note that the 5-leaf and 8-leaf cases in Table 1 differ only in *q*_init_. Figure 12 (b) shows that the structure of the 5-leaf case is implicitly embedded in the 8-leaf case: the five parastichies in the reverse direction reflect the 5-leaf arrangement on which the eight leaves of each circular ring are built (8 = 5 + 3). Therefore, we note that this fact does not contradict the robustness of the 5-leaf and 8-leaf cases.

We emphasize again, however, that the essential part of our results, i.e., the circularization near the center, the confinement by circularization, and the transitions generating the saturated Fibonacci sequence, is robust against the change of the parameters. To show this, we have presented the results computed with the two different parameter sets in Figures 3–7 and 8.

### 3.3. Numerical result of a 3-leaf case

Figure 9 shows the results of a 3-leaf case by using the parameters in Table 1.

**Figure 9.**
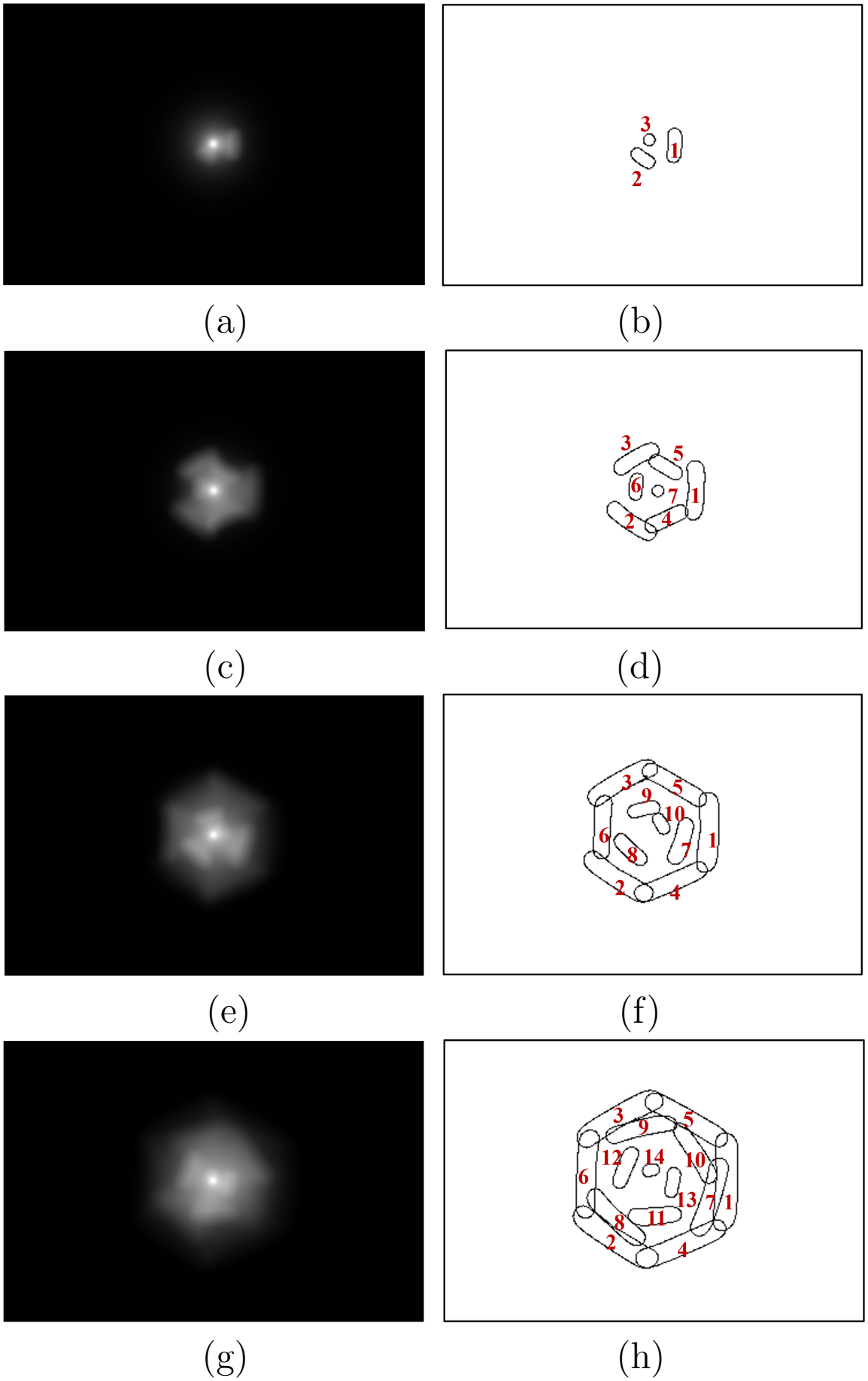
Numerical computation results of a 3-leaf case: density of repulsive matter and mathematical leaves: (a) and (b): *t* = 42, (c) and (d): *t* = 46, (e) and (f): *t* = 50, and (g) and (h): *t* = 54. The numbers attached to the mathematical leaves indicate the order of their generation.

We observe the saturated Fibonacci sequence, (1, 1, 2, 3, 3, 3, …) for this case. In this case, only three mathematical leaves are needed to enclose the inner region because the mathematical leaves grow rapidly in the longitudinal direction. We observe high-density areas of repulsive matter due to the trajectory of the moving mathematical leaves in the repulsive matter density figures, but they do not seem to influence others due to confinement by the circularization. Further, its parastichy is given by (3, 2), as shown in Figure 10 (a) and (b). The reason that the parastichy (3, 2) appears is that one of the three is slightly inside.

**Figure 10.**
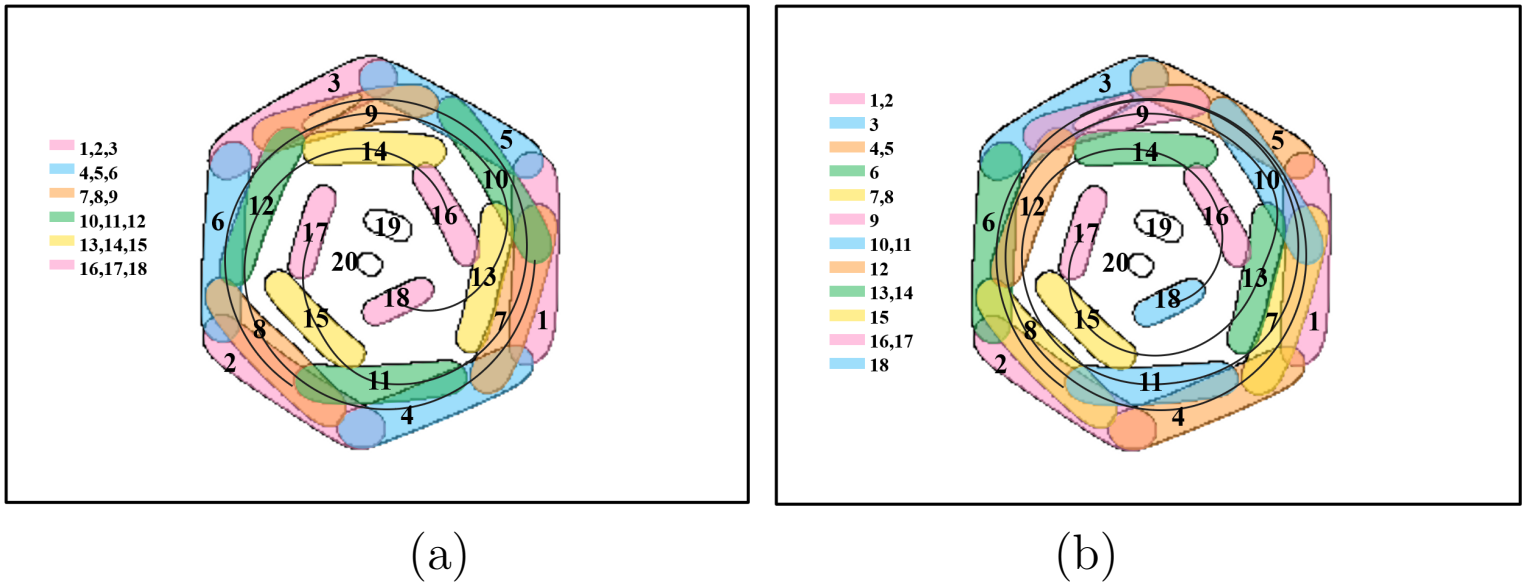
Numerical computation result of a 3-leaf case with parastichy (3, 2) at *t* = 60: (a) three parastichies in the forward direction and (b) two parastichies in the reverse direction. In (a), the mathematical leaves are colored in groups of three consecutive generation numbers; in (b), they are colored so that the leaves coming from the one-leaf circular rings and those coming from the two-leaf circular rings are distinguished.

As mentioned in Subsection 3.2.1, there naturally appears the parastichy (3, 2), and the reason why it appears is also clear.

### 3.4. Numerical result of an 8-leaf case

Figure 11 shows the results of an 8-leaf case by using the parameters in Table 1. We observe the saturated Fibonacci sequence, (1, 1, 2, 3, 5, 8, 8, 8, …) for this case.

**Figure 11.**
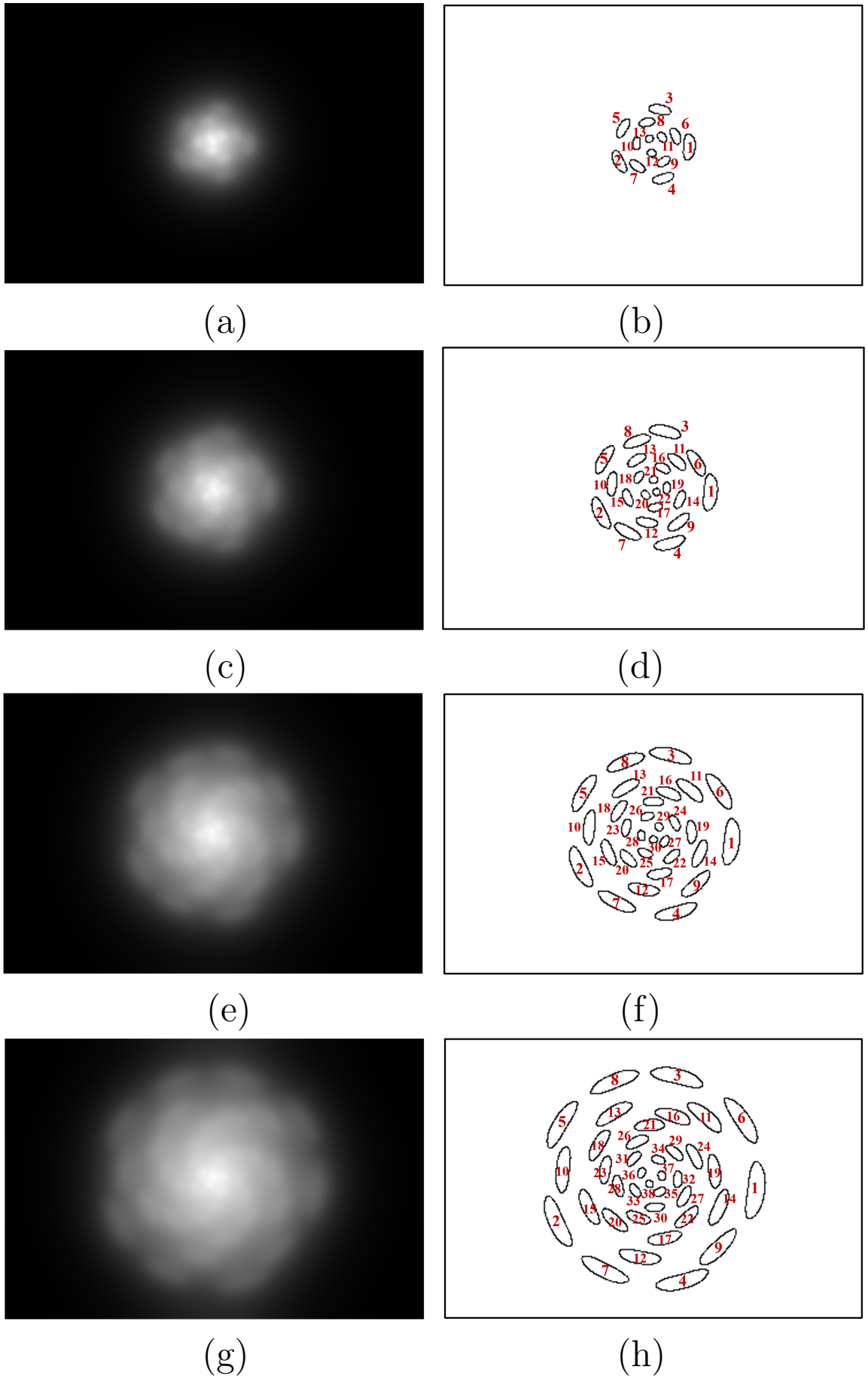
Numerical computation results of an 8-leaf case: density of repulsive matter and mathematical leaves: (a) and (b): *t* = 160, (c) and (d): *t* = 220, (e) and (f): *t* = 280, and (g) and (h): *t* = 340. The numbers attached to the mathematical leaves indicate the order of their generation.

**Figure 12.**
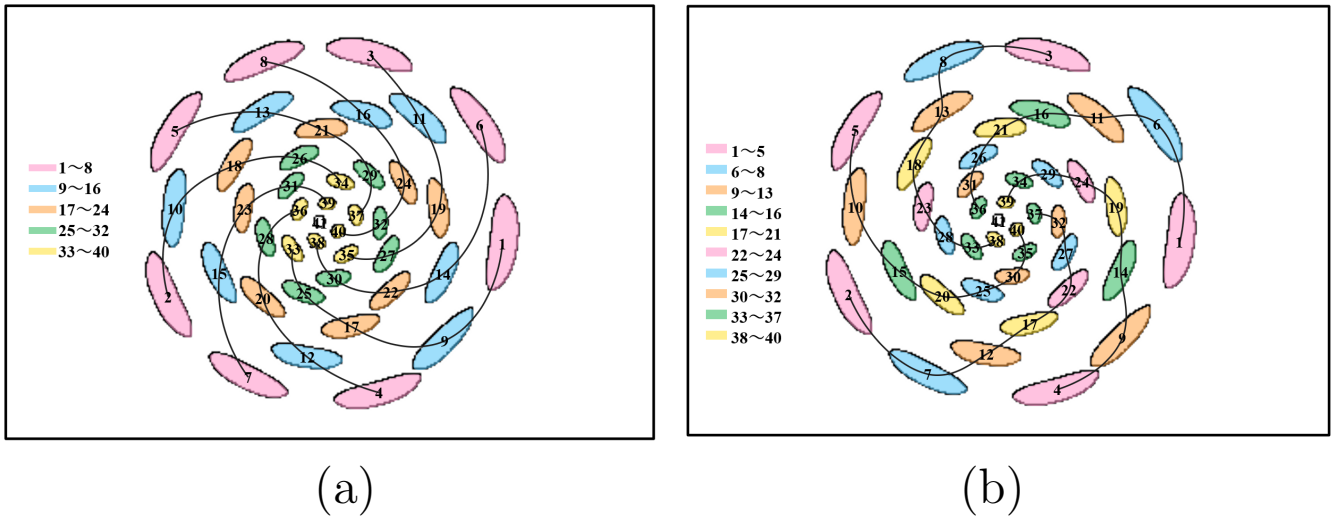
Numerical computation result of an 8-leaf case with parastichy (8, 5) at *t* = 360: (a) eight parastichies in the forward direction and (b) five parastichies in the reverse direction. In (a), the mathematical leaves are colored in groups of eight consecutive generation numbers; in (b), they are colored so that the leaves coming from the three-leaf circular rings and those coming from the five-leaf circular rings are distinguished.

Since the mathematical leaves grow slowly and vertically, many are needed to enclose the inner region. In this case, eight mathematical leaves are required. Typically, we observe the confinement of the repulsive matter field by circularization more easily than in the 5-leaf case, even though the configuration is not well-aligned. Despite the ambiguity in the definition of the saturated Fibonacci sequence, it can be regarded as such.

As mentioned in Subsection 3.2.1, there naturally appears the parastichy (8, 5) in Figure 12 and the reason why it appears is also clear. In this case, since three leaves of the eight leaves in each circle are slightly inside, there appear 5 screw curves.

### 3.5. Numerical result of a 7-leaf case

Figure 13 shows the results. In this case, we set *ε*_g_ such that the circumference of the circle with radius *ε*_g_ is several times the diameter 2*r*_init_ of the initial mathematical leaf, although such a situation is out of the parameter region that we assume. Then due to the condition of *ε*_g_ and *r*_init_, the position of the generating mathematical leaf is determined by the older ones and the generating mathematical leaves are aligned in a circular ring with the initial radius (*ε*_g_), without the influence of the new mathematical leaves on the old ones. The confinement by circularization works well but even in our model, the mechanism as mentioned in Subsection 3.2 cannot work well, and thus in this case, we cannot observe the Fibonacci sequence. Because of the circularization, we find the seven mathematical leaves at a very early time, as in Figure 13 (a); this number is of the same order as 2*ε*_g_*π/*(2*r*_init_) ≈5.2. We note that the value 5.2 corresponds to seven: since each mathematical leaf moves outward away from the center after its generation, the number of mathematical leaves becomes stable (seven in this case) on a circle whose radius is slightly larger than *ε*_g_. This computation reminds us of the experimental results of the Douady-Couder experiment. We consider that our model is connected with the Douady-Couder experiment [DC1]. Since our model was inspired by the Douady-Couder experiment, it can be considered a revised version of their model.

**Figure 13.**
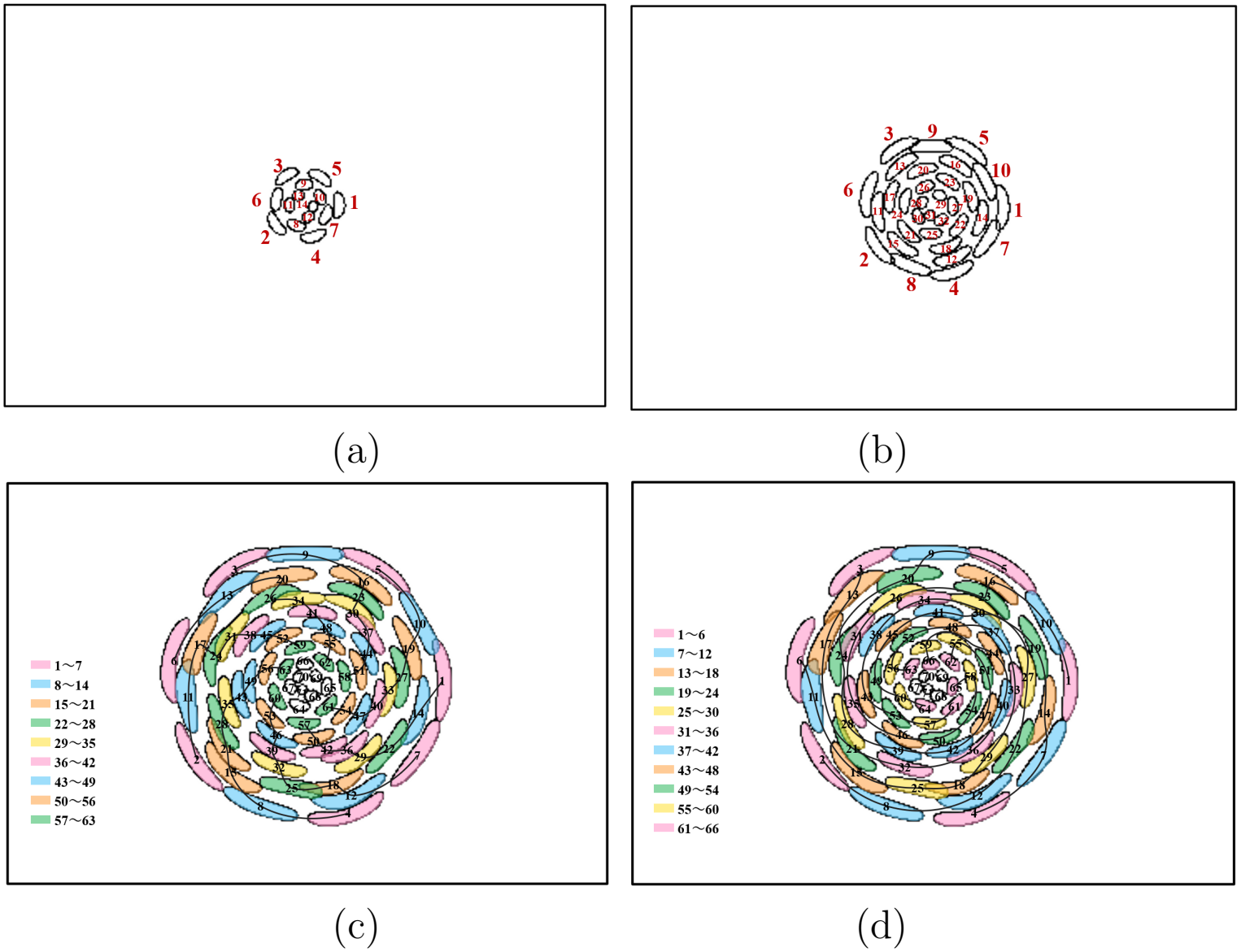
Numerical computation results of a 7-leaf case: (a) *t* = 20, (b) *t* = 40, and *t* = 80 with parastichy (7, 6) in (c) and (d): (c) seven parastichies in the forward direction and (d) six parastichies in the reverse direction. In (c) and (d), the mathematical leaves are colored in groups of seven and six consecutive generation numbers, respectively. The numbers attached to the mathematical leaves indicate the order of their generation.

**Figure 14.**
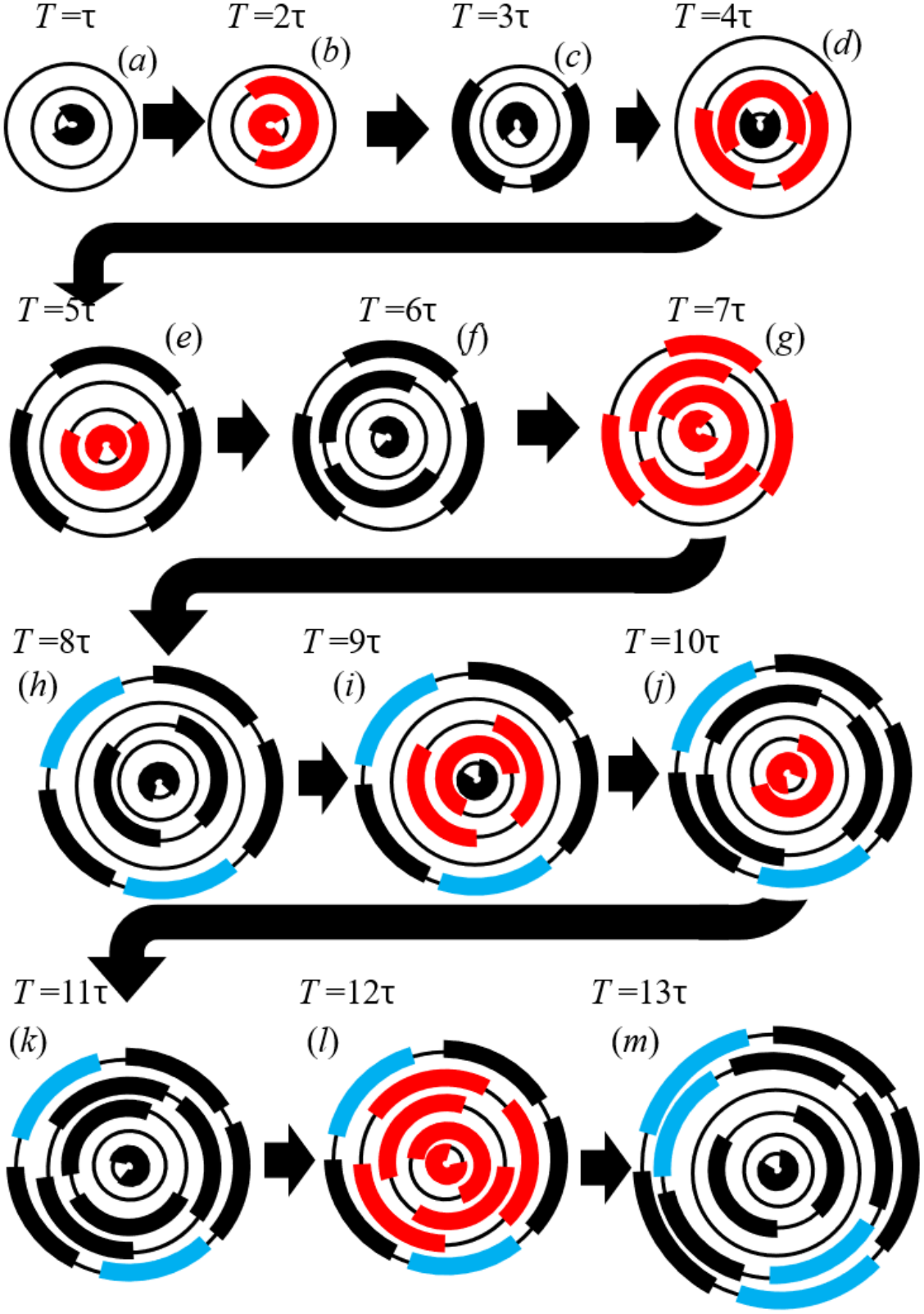
Discrete diagram of a 5-leaf case: They correspond to Figure 6 (a)–(m), whose labels are written in the figure. The red curves correspond to the transitions acted by GL(2, ℤ). The blue curves indicate the arcs coming from the two-arc site *C*_3_.

Figure 13 (c) shows the screw-like configurations. Depending on the situation, we encounter a non-Fibonacci sequence.

Further, its parastichy is given by (7, 6), as shown in Figure 13 (c) and (d), which is described in [GDD] and corresponds to the quasi-symmetric case. Along five of the seven parastichies in Figure 13 (c), the color advances by exactly one group from leaf to leaf. On the remaining two, the sequence is interrupted at two places, where the mathematical leaves 21 and 22, and the mathematical leaves 42 and 43, occupy each other’s expected positions. Exchanging the generation numbers within each pair makes the color sequence regular on all seven parastichies. The two mathematical leaves of each pair were generated consecutively and lie at almost the same distance from the center at *t* = 80; the deviation is thus a local exchange in the order of generation between neighboring mathematical leaves, not a breakdown of the arrangement of the seven parastichies. This system represents a phenomenon that lies outside the parameter space that we have assumed, and it is not subject to the actions of GL(2, ℤ) as we have conceived them. Therefore, its appearance cannot be explained by our assumed model.

## 4. A Number-theoretic interpretation

### 4.1. Discretizing the geometrical results by the circular-arc diagrams

Following Figure 6, we express the configuration of the mathematical leaves in terms of the discretized geometrical diagram, or the circular-arc diagram in Figure 14. In Figure 14, (a), (b), …, (m) correspond to those in Figure 6.

Moving towards less repulsive matter naturally leads us to the concept of the covering rate. In areas that are uncovered, where the gradient of the repulsive matter is steep, mathematical leaves move faster. If the covering is insufficient, the mathematical leaves move to fill the empty space, increasing the covering rate. Furthermore, all mathematical leaves are repelled by the repulsive matter. Therefore, they can be approximated by the circular-arc diagrams, or the configuration of arcs on circles as follows.

#### 4.1.1. Covering rate

As illustrated in Figure 14, we consider the dynamics of the arcs in ℝ^2^ −{0}, where 0 is the origin, for time *t* ∈ℝ_≥0_.

We assume that the arcs *A*_*j*_ with length |*A*_*j*_| are disjoint from each other and belong to site circles *C*_*n*_ with the same origin and different radii, *R*_*n*_ = *δn*, (*n* = 1, 2, 3, …) for *δ >* 0.

For arcs *A*_*k*_, *A*_*k*+1_, …, *A*_*l*_ belonging to a site circle *C*_*i*_, the covering rate is defined by

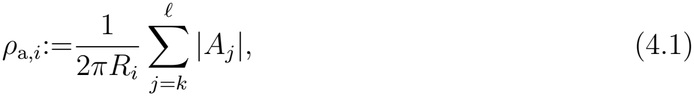

where |*A*_*j*_| is the arclength of *A*_*j*_. By assuming that |*A*_*k*_| = |*A*_*k*+1_| = ⋯ = |*A*_*l*_| and putting *a*_*i*_ := |*A*_*k*_|*/*(2*πR*_*i*_), the arclength normalized by the circumference of *C*_*i*_, we say that **the covering rate converges** if *ρ*_a,*i*_ *<* 1 and *ρ*_a,*i*_ + *a*_*i*_ *>* 1. Further, if the covering rate falls below a certain threshold as *a*_*i*_ decreases over time, then we encounter the transition, as we will explain later. In this case, we say that *ρ*_a,*i*_ is critical. For a sufficiently large *N*, we say that **the saturation occurs** so that the number of arcs *r*_*i*_ in *C*_*i*_ is constant for *i* ≥*N*, i.e., *r*_*i*_ = *r*_*i*+1_ whenever both *r*_*i*_ and *r*_*i*+1_ are nonzero.

We will interpret this covering rate by the angle expression. We have the projection map *p* : *C*_*i*_ → *C*_1_, *p*(*R*_*i*_, *θ*) = (*R*_1_, *θ*), where (*r, θ*) denotes the polar coordinates with the pole at the origin. By the map *p*, we can consider the subset 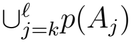 of *C*_1_. Then we introduce

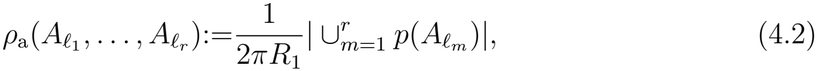

where | *·* | means the arclength of the union, in which overlapping parts are counted only once. For arcs *A*_*i*,1_, *A*_*i*,2_, …, 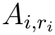 belonging to the site circle *C*_*i*_ and arcs *A*_*j*,1_, 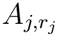 belonging to *C*_*j*_ (*i* ≠ *j*), the covering rate *ρ*_a,*i,j*_ is defined by

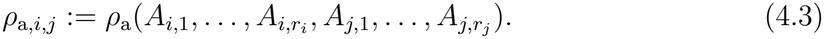

#### 4.1.2. Interpretation of numerical results according to the rules

We employ the following rules:

(R1) *A*_*j*_ is generated in *C*_1_ at time *T* = *jτ* with *ρ*_a,1_ *>* 1*/*2; if *A*_*j*−1_ exists in *C*_1_ and *C*_2_ is empty, *A*_*j*−1_ in *C*_1_ moves to *C*_2_ with *ρ*_a,2_ *>* 1*/*2.

(R2) *A*_*j*_ belonging to *C*_*i*_ has the same arclength, *a*_*i*_.

(R3) Every *A*_*j*_ behaves repulsively, and thus the covering rate *ρ*_a,*i,i*+1_ if *ρ*_a,*i*+1_ ≠ 0, or *ρ*_a,*i,i*+2_ if *ρ*_a,*i*+1_ = 0 is the maximum possible value. The position moves in such a way as to preserve the previous direction (angle) as much as possible.

(R4) The arclength *a*_*i*_(*T* ) continuously becomes smaller after *ρ*_a,*i*_ converges over time *T* ; *A*_*j*_ shrinks to each center belonging to the curve, *C*_*i*_ for *i < N* .

(R5) Once the converged covering rate *ρ*_a,*i*_ is less than a certain ratio, i.e., is critical, the arcs 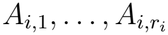 in *C*_*i*_ and 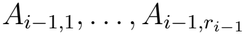 in *C*_*i*−1_ transition to *C*_*i*+1_. We carry out the transitions from the outside to the inside, or from *i* = *N−* 1 to *i* = 2.

(R6) At *T* = *lτ*, if the arcs 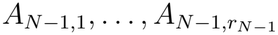 in *C*_*N*−1_ and 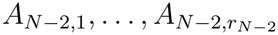 in *C*_*N*−2_ transition to *C*_*N*_, then, for *i* ≥*N*, the arcs 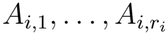 in *C*_*i*_ move to *C*_*i*+1_, in order from the outside, i.e., from *i* = ∞ down to *i* = *N*, including the case *r*_*i*_ = 0. Then the saturation, in the sense defined above, occurs for *i* ≥*N* .

#### 4.1.3. Circular-arc diagrams

We explain the time evolution of the mathematical leaves in Figure 6 (a)–(m), using the circular-arc diagrams in Figure 14 as a discrete model to demonstrate the algorithms behind our continuous model. Figure 14 (a)-(m) correspond to Figure 6 (a)-(m), respectively. Mathematically, we demonstrate the characteristics of the solution space of our moving boundary problem.

1. At *T* = *τ* (Figure 6 (a)), we generate an arc *A*_1_ at *C*_1_ with the covering rate *ρ*_a,1_ *>* 1*/*2 or |*A*_1_| *> πR*_1_. We assume that *A*_1_ = {(*R*_1_, *θ*) | *θ* ∈ [*θ*_1,1,−_, *θ*_1,1,+_]}.
2. At *T* = 2*τ* (Figures 6 and 14 (b)), we generate an arc *A*_2_ at *C*_1_ with *ρ*_a,1_ *>* 1*/*2 or |*A*_2_| *> πR*_1_. Due to the rule (R1), *A*_1_ = {(*R*_1_, *θ*) | *θ* ∈ [*θ*_1,1,−_, *θ*_1,1,+_]} moves to the site circle *C*_2_ by *A*_1_ = {(*R*_2_, *θ*) j *θ* 2 [*θ*_1,1,−_, *θ*_1,1,+_]g such that |*A*_1_| = 2*πR*_2_ *a*_2_ with *ρ*_a,2_ *>* 1*/*2. By the rule (R3) that *A*_*j*_ behaves repulsively and the covering rate *ρ*_a,1,2_ should be maximum, *A*_2_ should be set on the opposite side of *A*_1_. Then *ρ*_a,2_ is critical. *A*_1_ and *A*_2_ will transition to *C*_3_ at *T* = 3*τ* . This situation is marked by red arcs in Figure 14.
3. At *T* = 3*τ* (Figures 6 and 14 (c)), *A*_1_ and *A*_2_ transition to *C*_3_ and then an arc *A*_3_ is generated at *C*_1_ with *ρ*_a,1_ *>* 1*/*2 or |*A*_3_| *> πR*_1_. Due to the rule (R5), *A*_1_ in *C*_2_ and *A*_2_ in *C*_1_ move to *C*_3_ with 1*/*3 *< a*_3_ *<* 1*/*2 so that they preserve their angular distributions. Then by *A*_1_ and *A*_2_, the covering rate *ρ*_a,3_ converges. By the rule (R3) that *A*_*j*_ behaves repulsively and the covering rate *ρ*_a,1,3_ should be maximum, the configuration of *A*_3_ is determined. Although there is ℤ_2_-symmetry, where ℤ_2_ := {*σ*^*i*^| *σ*^2^ = 1} is the cyclic group of order 2, the symmetry must be broken. In other words, there occurs a spontaneous symmetry breaking. *A*_3_ should be set in *C*_1_ on the opposite side of *A*_1_ and *A*_2_.
4. At *T* = 4*τ* (Figures 6 and 14 (d)), *A*_3_ moves to *C*_2_ and *A*_4_ is generated in *C*_1_. *ρ*_a,3_ is critical. The arcs *A*_1_ and *A*_2_ in *C*_3_ and *A*_3_ in *C*_2_ will transition to *C*_4_, which are marked by red arcs.
5. At *T* = 5*τ* (Figures 6 and 14 (e)), *A*_1_ and *A*_2_ in *C*_3_ and *A*_3_ in *C*_2_ transition to *C*_4_, *A*_4_ moves to *C*_2_, and *A*_5_ is generated in *C*_1_. The covering rate *ρ*_a,4_ converges. Since *ρ*_a,2_ is critical, *A*_4_ at *C*_2_ and *A*_5_ at *C*_1_ will transition to *C*_3_, which are marked by red arcs.
6. At *T* = 6*τ* (Figures 6 and 14 (f)), *A*_4_ at *C*_2_ and *A*_5_ at *C*_1_ transition to *C*_3_, and *A*_6_ is generated. The covering rate *ρ*_a,3_ converges after *A*_4_ and *A*_5_ move to *C*_3_.
7. At *T* = 7*τ* (Figures 6 and 14 (g)), *A*_6_ in *C*_1_ moves to *C*_2_ and *A*_7_ is generated in *C*_1_. Then *ρ*_a,2_ and *ρ*_a,4_ are critical since these arcs become smaller. The arcs *A*_1_, *A*_2_ and *A*_3_ in *C*_4_ and *A*_4_ and *A*_5_ in *C*_3_ will transition to *C*_5_, and *A*_6_ in *C*_2_ and *A*_7_ in *C*_1_ will transition to *C*_3_, which are marked by red arcs.
8. At *T* = 8*τ* (Figures 6 and 14 (h)), the transition occurs and *A*_8_ is generated in *C*_1_. The covering rates, *ρ*_a,3_ and *ρ*_a,5_, converge since *A*_6_ and *A*_7_ move to *C*_3_ and *A*_1_, …, *A*_5_ move to *C*_5_. Here *A*_4_ and *A*_5_ are marked by blue arcs coming from the two-arc site *C*_3_.
9. At *T* = 9*τ* (Figures 6 and 14 (i)), *A*_8_ moves to *C*_2_ and *A*_9_ is generated at *C*_1_. Then, *ρ*_a,3_ is critical and *A*_6_, *A*_7_ and *A*_8_ will transition to *C*_4_, which are marked by red arcs.
10. At *T* = 10*τ* (Figures 6 and 14 (j)), *A*_6_, *A*_7_ and *A*_8_ transition to *C*_4_, *A*_9_ moves to *C*_2_ and *A*_10_ is generated at *C*_1_. Then, the covering rate *ρ*_a,4_ converges since *A*_6_, *A*_7_ and *A*_8_ move to *C*_4_. The covering rate *ρ*_a,2_ is critical and *A*_9_ and *A*_10_ will transition to *C*_3_, which are marked by red arcs.
11. At *T* = 11*τ* (Figures 6 and 14 (k)), *A*_9_ and *A*_10_ transition to *C*_3_, and *A*_11_ is generated in *C*_1_. Then, the covering rate *ρ*_a,3_ converges since *A*_9_ and *A*_10_ move to *C*_3_.
12. At *T* = 12*τ* (Figures 6 and 14 (l)), *A*_11_ in *C*_1_ moves to *C*_2_ and *A*_12_ is generated. Then, *ρ*_a,2_ and *ρ*_a,4_ are critical since these arcs become smaller. The arcs *A*_6_, *A*_7_ and *A*_8_ in *C*_4_ and *A*_9_ and *A*_10_ in *C*_3_ will transition to *C*_5_, and *A*_11_ in *C*_2_ and *A*_12_ in *C*_1_ will transition to *C*_3_, which are marked by red arcs.
13. At *T* = 13*τ* (Figures 6 and 14 (m)), *A*_1_, …, *A*_5_ in *C*_5_ move to *C*_6_, the transitions occur and *A*_13_ is generated. Then, the covering rate *ρ*_a,5_ and the covering rate *ρ*_a,3_ converge since *A*_6_, …, *A*_10_ move to *C*_5_ and *A*_11_ and *A*_12_ move to *C*_3_. The covering rate *ρ*_a,6_ also converges due to the saturation. Here *A*_9_ and *A*_10_ are marked by blue arcs coming from the two-arc site *C*_3_.

#### 4.1.4. Interpretation

Here we interpret the above and Figure 14 as a discrete model and provide some comments and remarks.

1. The above results completely correspond to those of our moving-boundary problem, as shown in Figure 6, although *C*_1_ and *C*_2_ are slightly exaggerated. Figure 14 (a)–(m) correspond to Figure 6 (a)–(m) respectively. In other words, the above rules exist implicitly and govern the behavior of the mathematical leaves in Figure 6, even though there is a difference between them: in numerical simulations, the arrangement of mathematical leaves from the center outward is determined by interactions mediated by repulsive matter. In the discrete model, however, the arrangement is determined from the outside in because repulsive matter has been excluded.
2. *Generation:* At each time *T* = *jτ* (*j* = 1, 2, …) a new arc is generated on *C*_1_ with *ρ*_a,1_ *>* 1*/*2, so that *C*_1_ carries exactly one arc. We also set *C*_2_ to carry one arc. These correspond to the initial terms *r*_1_ = *r*_2_ = 1 of the saturated Fibonacci sequence. This contrasts with the 7-leaf case in Subsection 3.5.
3. *Timing and pairing of the transitions*. The transitions in the rule (R5) take place only at the times of generation. At such a time, let *C*_1_, …, *C*_*k*_ (*k < N* ) be the circles that are consecutively occupied from *C*_1_. They are paired from the outside as (*C*_*k*_, *C*_*k−*1_), (*C*_*k−*2_, *C*_*k−*3_), …, and the rule (R5) is applied only to these pairs. When *k* is odd, the remaining circle *C*_1_ is paired with the empty “*C*_0_”, that is, the arc on *C*_1_ moves to *C*_2_. If the circle to which a pair moves is occupied by saturated arcs, the arcs in it and in the outer circles are shifted outward by one circle by the rule (R6), as in step (13). We assume that, for each pair (*C*_*i*_, *C*_*i−*1_) with *i≥* 2, the circle *C*_*i*_ has become critical at the preceding step, as stated in steps (2), (4), (5), (7), (9), (10) and (12). Then we realize that *r*_*i*_ = *r*_*i−*1_ + *r*_*i−*2_ for *N ≥ i ≥* 2 by letting *r*_1_ = 1 and *r*_0_ = 0, and *r*_*i*_ = *r*_*i−*1_ for *i > N* = 5.
4. Similar to the 5-leaf case, the Fibonacci sequence appears in our model and saturates at a certain Fibonacci number as seen in Subsections 3.3 and 3.4. In other words, Figure 14 also illustrates the characteristics of the numerical results for the 3-leaf and 8-leaf cases in Subsections 3.3 and 3.4. This means that the above rules underlie the behavior of the mathematical leaves in our solutions.
5. We notice that the rules also demonstrate how the property of the arcs (or mathematical leaves) repelling one another gives rise to screw symmetry, which is a key concept in the study of geometry.
6. As mentioned in Subsection 3.2.1, there naturally appears the parastichy in our model. In other words, if the blue arcs in Figure 14 move inward, then three additional curves will connect the centers of the neighboring arcs, in addition to the five curves that connect the centers of the corresponding arcs in each circle. If necessary, we can refine the above discrete system to include the appearance of the parastichy.
7. We can consider the 7-leaf case to be the saturated version, with 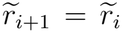 for 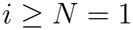and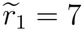.

### 4.2. Box-ball model

The previous discrete model reduces to the box-ball type model when we focus only on the number of arcs in the circles. The box-ball model exhibits many interesting phenomena, including a mathematical model for angiogenesis [MYMKT].

We may extract the box-ball correspondence as in Figure 15 corresponding to Figure 14. Each box corresponds to the site of the circle *C*_*i*_ and each square (ball) *{S*_*j*_ *}* _*j*=1,2,…_ corresponds to the arcs *A*_*j*_. The horizontal axis *i* corresponds to the subscripts *i* of the circles *C*_*i*_. Each site *i* has capacity *c*_*i*_ such that (*c*_*i*_)_*i*=1,2,…_ = (1, 1, 2, 3, 5, 5, 5, *· · ·* ). The square (ball) *S*_*i*_ is generated in *i* = 1 and moves to the right, that is, to boxes with larger indices. At the time step *t* = *l*, the number of *S*_*i*_(*l*) at site *i* is given by *r*_*i*_ at *t* = *l*. The rule is the same as Figure 14.

**Figure 15.**
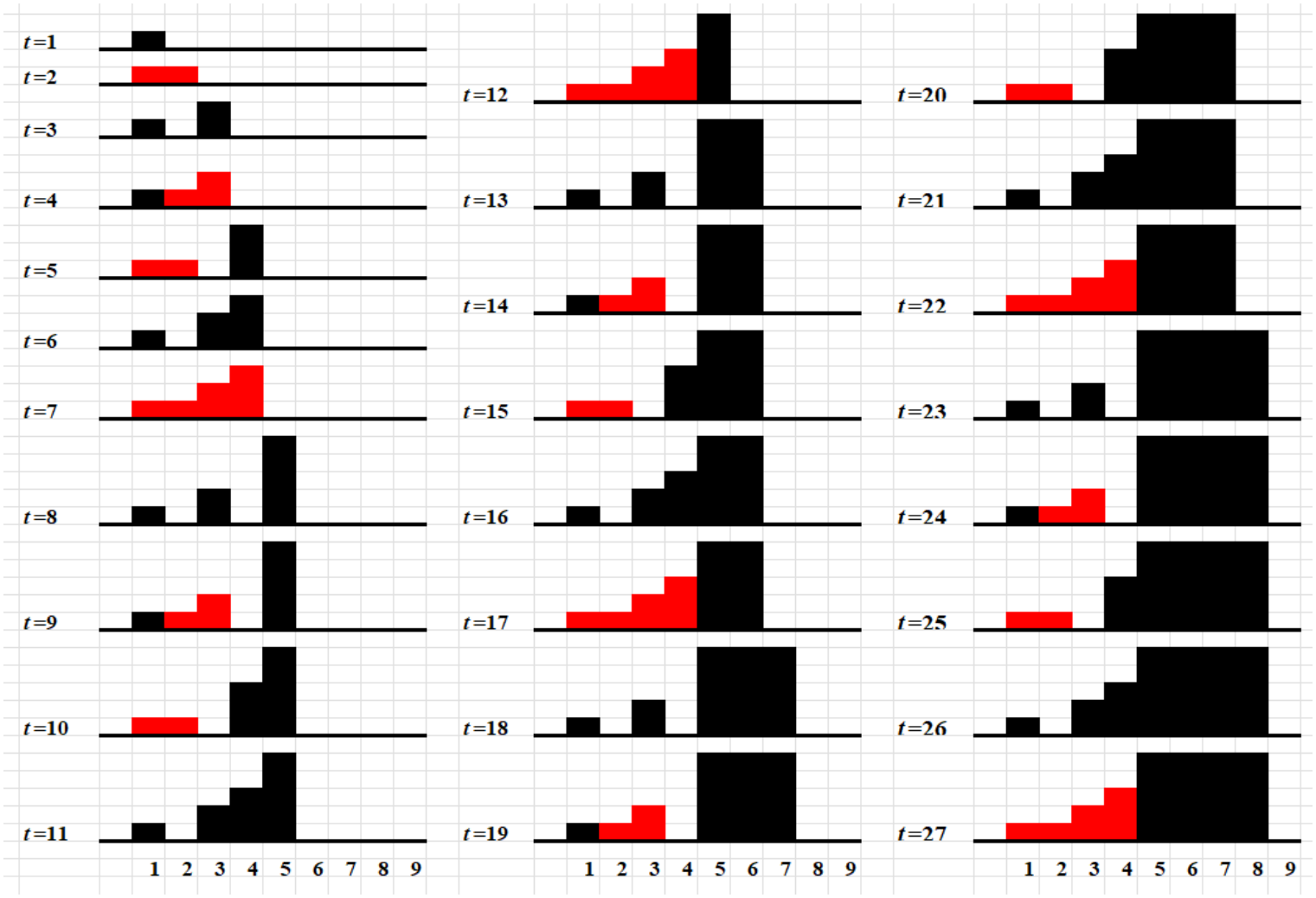
Box-ball model of a 5-leaf case: They correspond to Figure 14. The red lines correspond to the transitions acted by GL(2, ℤ).

For *i ≥* 5, we assume the shifting of the ball *S*_*i*_ at site *i* to site *i* + 1. The red parts in Figure 15 correspond to the red arcs in Figure 14. However, by letting *c*_*j*_ = 0 (*j ≤* 0), all the moves for *i < N* = 5 can be regarded as the action of *G∈* GL(2, ℤ) described in the following subsection. If *i* and *i −* 1 are occupied by the squares, there is the action so that these squares transition to *i* + 1. The actions are carried out sequentially, from larger *i* to 1.

We remark that this box-ball system has asymptotic states after infinite time, like Hilbertś infinite hotel [Kr]. In the hotel with infinite rooms, even when fully booked, the manager can easily accommodate one more guest by asking the guest in Room 1 to move to Room 2, the guest in Room 2 to move to Room 3, and so on, so that every guest moves from Room *n* to Room *n* + 1. This means that Room 1 is now available for the newcomer. This hotel is called the Hilbert hotel. In our model, for sufficiently large *n* and *r > n*, there are *f* squares (guests) in box (Room) *r*, where *f* is a Fibonacci number, *f* = 5 in Figure 15. In other words, our model works well even after infinite time passes from a mathematical viewpoint.

Of course, even after a finite number of time steps, this picture works well. It is obvious that our box-ball model is directly related to the action of *G ∈* GL(2, ℤ) in the following subsection. The action of *G* is crucial.

### 4.3. GL(2, ℤ)

The action of the GL(2, ℤ) group on this system is found by interpreting it in terms of circular-arc diagrams and the box-ball model;

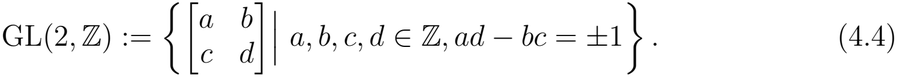

We consider elements in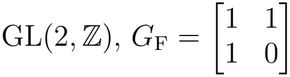, with det *G*_F_ = *−*1, and 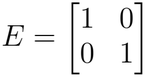and 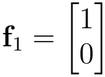. Then we have the group action on **f**_1_ by

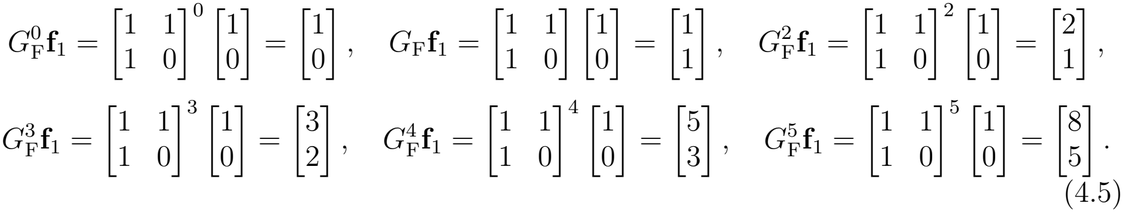

By letting 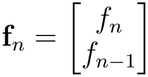, **f**_*n*+1_ = *G*_F_**f**_*n*_ reproduces the Fibonacci sequence *f*_*n*+1_ = *f*_*n*_ + *f*_*n−*1_ with *f*_1_ = 1 and *f*_0_ = 0,

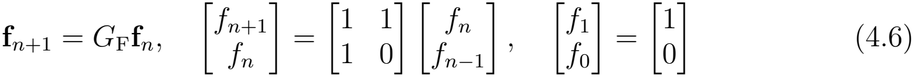

For *N* = 5 *> i ≥* 1, the lower and upper components in **f**_*i*_ correspond to the numbers of arcs in *C*_*i−*1_ and *C*_*i*_, *r*_*i−*1_ and *r*_*i*_, before the transition in Figure 14, and the upper element in *G*_F_**f**_*i*_ corresponds to the number of arcs in *C*_*i*+1_, *r*_*i*+1_. On the other hand for *i ≥ N, r*_*i*+1_ = *r*_*i*_.

In other words, by taking the upper component *a* of the vector 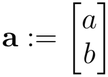 by *p*_+_, i.e., *a* = *p*_+_(**a**), the number of the arcs in *C*_*n*_ (or mathematical leaves on the *n*-th circular ring), *r*_*n*_ is given by

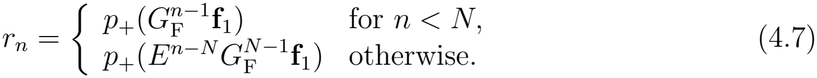

Since 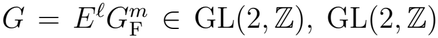governs our discrete models of the circular-arc diagrams and the box-ball system, and thus the solution space to our moving-boundary problem.

We note that even the 7-leaf case can be expressed by 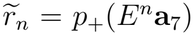 with 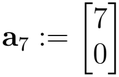 as the saturated one.

In other words, behind our mathematical model, the group GL(2, ℤ) exists and it acts on our model. Gauss found that these actions exist in optics, which is the prototype of the Hamiltonian mechanics. They act on the symplectic space or the space of the position and velocity. In Hamiltonian mechanics, position and velocity complement each other. Gauss regarded this complementary pair as analogous to the quotient and remainder in the Euclidean algorithm in number theory.

Due to the confinement by circularization, the arcs in the two circles play a crucial role, and the member arcs in each circle complement each other. Hence there is a non-trivial GL(2, ℤ) action as *G*_F_. *This non-trivial action by G*_F_ *is caused by the complementary nature of mathematical leaves and repulsive matter, realized as solutions to a moving-boundary problem*.

As mentioned in Subsection 3.5, we cannot find complementary circles in the 7-leaf case due to the poor conditions of the generating mathematical leaves, even though confinement by circularization works well. In other words, circularization confines each circle too well at every time step, so the complementary pair of circles does not appear. Therefore, there is no non-trivial action *G*_F_ of GL(2, ℤ).

In other words, although we emphasize the importance of confinement by circularization, the complementary pair appears as a weak breaking of confinement. Both cooperate to construct the new state, as mentioned in Subsection 4.1. This is the action of the group GL(2, ℤ) or *f*_*n*_ = *f*_*n−*1_ + *f*_*n−*2_.

We consider that such a view cannot be obtained without Gauss’s vision of optics based on his mathematics of number theory. This may be why such a model has not been found before.

From this viewpoint, we may find different models which generate the Fibonacci sequence. This vision is very robust and natural.

We should note that the action of *G*_F_ characterizes the rational approximation of the golden ratio as the quadratic number, which was described well in Chapters 1 and 2 of Gauss’s work [G1]. For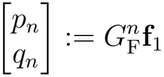, we have 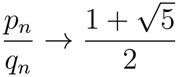 as *n → ∞*. This sequence is also related to the generalized Archimedean spirals. Since it is known that parabolic spirals have grain boundaries depending on the radius [SY], the Fibonacci sequence in our result could be interpreted as such boundaries. This point is discussed in the next subsection.

### 4.4 Comparison with the parabolic spiral

As shown in Figure 16 (a), in the parabolic spiral lattice of Vogel [Vo],

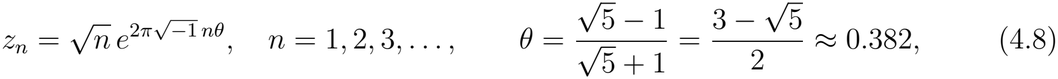

the points whose indices are Fibonacci numbers appear near the positive part of the *x*-axis (the green half-line) [SY, YaS1], where 2*πθ* corresponds to the golden angle 137.5^*°*^. We denote these indices by *n*_*i*_ (*i* = 1, 2, …) in increasing order. Using the Fibonacci numbers *f*_*n*_ (*f*_0_ = 0, *f*_1_ = 1) in Subsection 4.3, we have *n*_*i*_ = *f*_*i*+1_, i.e., *n*_*i*_ = 1, 2, 3, 5, 8, 13, 21, ….

**Figure 16.**
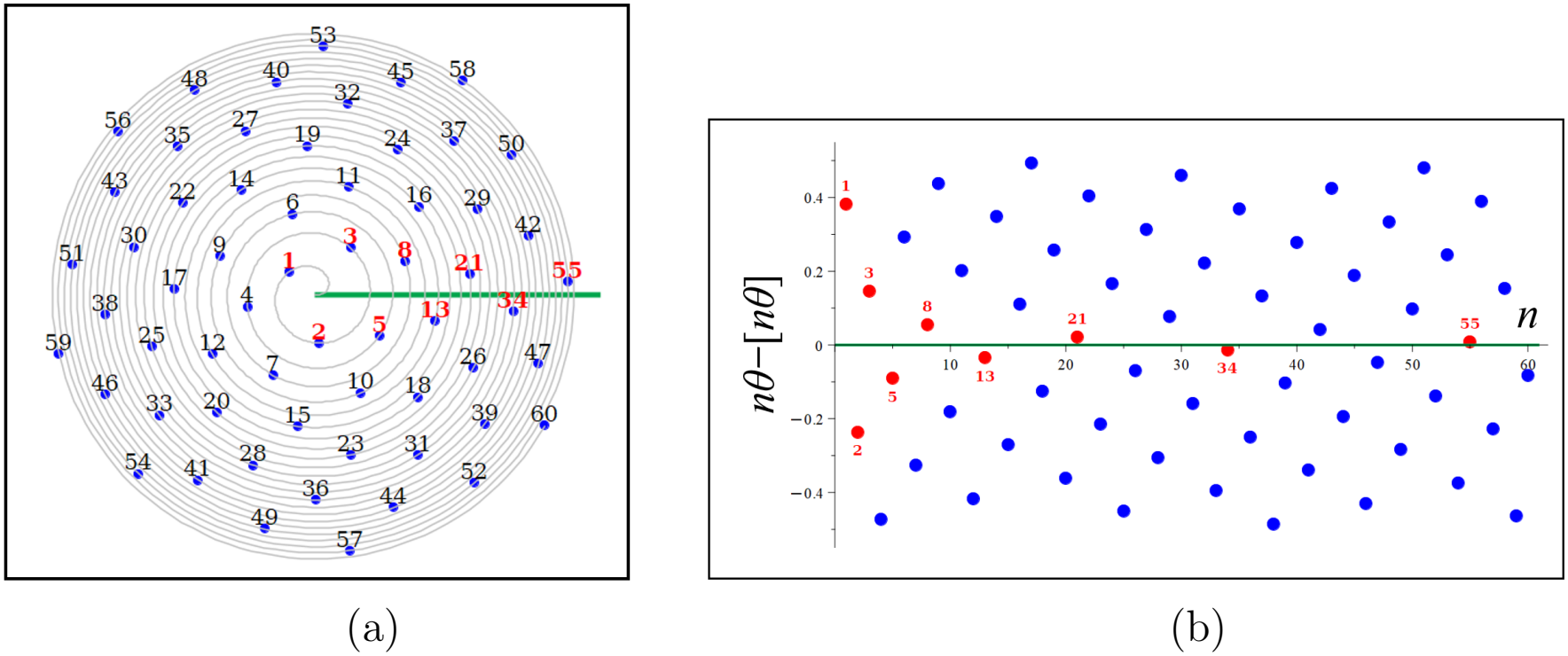
(a) The parabolic spiral lattice 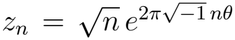 with 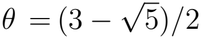 the Fibonacci numbers are shown in red, and the green line is the positive part of the *x*-axis. (b) (*n*, ⟨*nθ* ⟩), where ⟨*nθ* ⟩ = *nθ−* [*nθ*] and [*x*] is the integer nearest to *x*; the Fibonacci numbers are shown in red.

The point *z*_*n*_ lies on the continuous parabolic spiral curve (gray) which starts at the origin (*n* = 0), and it is reached after *nθ* turns. We count the intersection points of the green half-line and the spiral curve from the center, where the center is regarded as the 0th one. If the intersection point nearest to 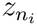 is the *m*_*i*_th one, the fact that 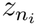 lies near the half-line means *n*_*i*_*θ ≈ m*_*i*_, i.e., *θ ≈ m*_*i*_*/n*_*i*_. From Figure 16 (a), we find *m*_*i*_ = 0, 1, 1, 2, 3, 5, 8, …, i.e., *m*_*i*_ = *f*_*i−*1_. In terms of 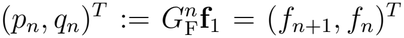 in Subsection 4.3, we have *n*_*i*_ = *p*_*i*_ and *m*_*i*_ = *q*_*i−*1_. Hence Figure 16 (a) shows that *θ* is approximated by *m*_*i*_*/n*_*i*_, and

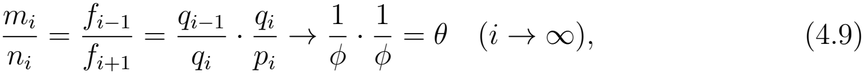

where we used 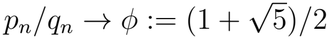 in Subsection 4.3.

By Binet’s formula, the accuracy of the approximation is given exactly by

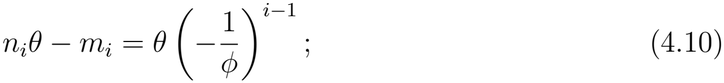

the error is multiplied by 1*/ϕ* and changes its sign as *i* increases by one. Figure 16 (b) shows ⟨*nθ*⟩ := *nθ* − [*nθ*] against *n*, where [*x*] denotes the integer nearest to *x*; the points with *n* = *n*_*i*_ (red) approach 0 rapidly, alternately from above and below. Thus, behind the parabolic spiral, there is the GL(2, ℤ) action *G*_F_ in the sense of elementary number theory, i.e., as the rational approximation of *θ*, whose continued fraction expansion is *θ* = [0; 2, 1, 1, 1, …] [G1, HW].

We note that, since *θ* = 1 − 1*/ϕ*, we may consider *θ*^*′*^ := *θ* − 1 = −1*/ϕ* instead of *θ*. Since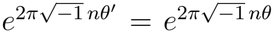, the points of the parabolic spiral lattice are unchanged, whereas the continuous parabolic spiral curve in Figure 16 (a) winds in the opposite direction and more times. Then the index 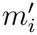 of the intersection point of the curve and the half-line near 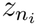 increases to 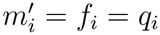, and 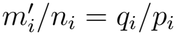 approximates 1*/ϕ*. This corresponds to regarding the divergence angle as *−*222.5^*°*^ instead of 137.5^*°*^. Moreover, 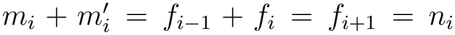 holds. Thus, as partners of the Fibonacci number *n*_*i*_ = *f*_*i*+1_ appearing in Figure 16 (a), *m*_*i*_ = *f*_*i−*1_ and 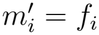 are implicitly present.

As a criterion to measure how far the patterns obtained in our model differ from the parabolic spiral lattice, we examine whether such a half-line exists. Figure 17 shows (a) the 5-leaf case at *t* = 340, (b) the 5-leaf (alt.) case at *t* = 200 and (c) the 8-leaf case at *t* = 360, where the mathematical leaves are numbered in the reverse order of their birth, i.e., the youngest one is numbered 1. Since *n* increases outward also in the parabolic spiral lattice, this numbering allows a direct comparison with Figure 16 (a). The mathematical leaves numbered by the Fibonacci numbers 1, 2, 3, 5, 8, 13, 21, 34 are colored pink.

**Figure 17.**
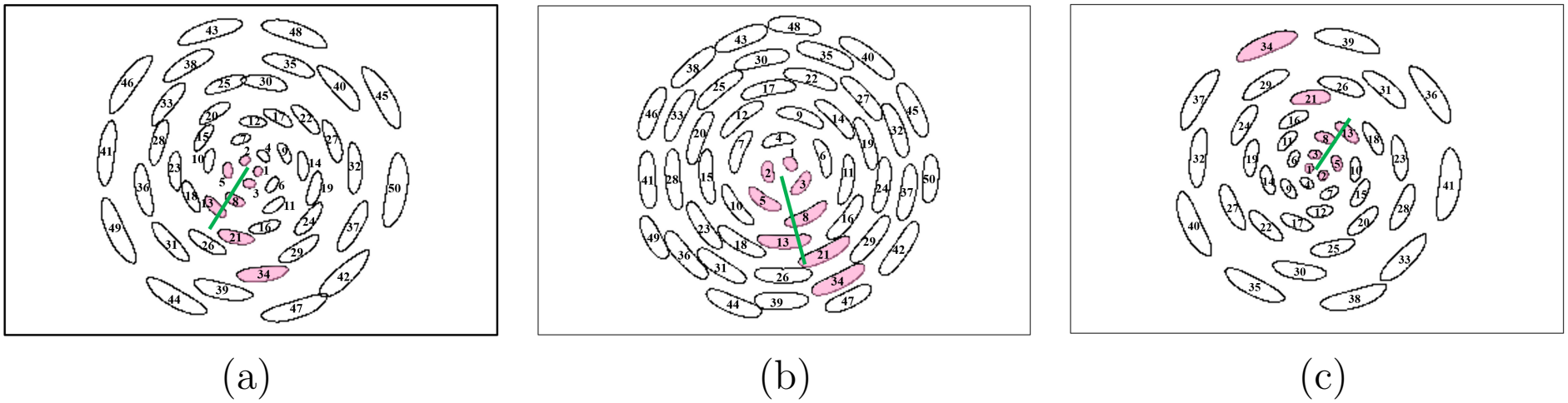
Rational approximation and the saturated Fibonacci sequence in our model: (a) the 5-leaf case (*t* = 340), (b) the 5-leaf (alt.) case (*t* = 200) and (c) the 8-leaf case (*t* = 360). The mathematical leaves are numbered in the reverse order of their birth (the youngest one is 1); those numbered by the Fibonacci numbers are colored pink, and the green line shows the half-line.

As seen in Figure 17, in the 5-leaf and 8-leaf cases, the mathematical leaves up to 13 lie near a half-line (green) as in the parabolic spiral lattice, whereas 21 and 34 deviate from it. In the 5-leaf (alt.) case, the arrangement corresponds to the parabolic spiral lattice up to 21, beyond the saturation number.

This deviation corresponds to the saturation of the Fibonacci sequence in our model. The order of the parabolic spiral is kept because *n*_*i*_ = *f*_*i*+1_ continues indefinitely as the Fibonacci sequence. In our model, on the other hand, the number of mathematical leaves in each circular ring increases according to the Fibonacci sequence only up to a certain stage, and then it stays constant (5 in the 5-leaf cases and 8 in the 8-leaf case). Hence the order of the parabolic spiral is interrupted somewhere and does not hold in the outer region; in our computations, it is interrupted between 13 and 21 in the 5-leaf and 8-leaf cases, and between 21 and 34 in the 5-leaf (alt.) case. Inside it, however, the arrangement in our model has the same order as the parabolic spiral lattice, and the rational approximations *m*_*i*_*/n*_*i*_ of *θ* appear in the same form. In this way, the GL(2, ℤ) action *G*_F_ shown in Subsection 4.3 is consistent with the number-theoretic GL(2, ℤ) action behind the parabolic spiral lattice from the viewpoint of the saturated Fibonacci sequence.

This fact shows that the GL(2, ℤ) action which appears behind our continuous dynamical system through the interaction of the complementary quantities from Gauss’s viewpoint has the same structure as the number-theoretic GL(2, ℤ) action, at least for the solutions obtained in this study. It is surprising that such a number-theoretic structure appears in solutions of a continuous system formulated as a moving-boundary problem, which contains neither a divergence angle nor a rule for the arrangement. Since this property is observed in all of the 5-leaf, 5-leaf (alt.) and 8-leaf cases with different parameters, it is not limited to isolated solutions, and this suggests that it is a property kept by a certain class of solutions. As far as we know, such a degree of consistency has not been shown from the standpoint of a continuous system; the previous models contain a rule that places leaves one by one at prescribed positions, or an inhibition given explicitly as a function of distances, as in the model of Douady and Couder [DC1]. On the other hand, through the understanding in Subsections 4.1 and 4.2, it is also a quite natural phenomenon that these solutions keep such number-theoretic properties.

Some ambiguity remains as to how far the green lines in Figure 17 should be extended, e.g., which point of each mathematical leaf should correspond to a point of the parabolic spiral lattice. However, we should note that, for example, for 13 there exist the Fibonacci numbers 5 (= *m*_*i*_) and 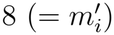 as its partners mentioned above.

## 5. Discussion and conclusion

In this paper, we proposed a simple mathematical model as a moving-boundary problem that generates the Fibonacci sequence and saturates at a specific Fibonacci number, inspired by an interpretation of succulent phyllotaxis. We implemented the computer simulation of the numerical experiment by applying the front-tracking approach, which originated in semiconductor process simulation, to this problem. As the radius of the circular ring increases, the gradient of the repulsive matter becomes relatively weaker as in Figure 4, and the widths of the mathematical leaves become sufficiently large. Consequently, the migration of mathematical leaves into the gaps becomes less likely, and the number of mathematical leaves becomes fixed and reaches saturation. Particularly our numerical results in Figures 9 and 5 seem to reproduce the characteristics of the succulent phyllotaxis in Figure 1. Our results also resemble some of the observations of phyllotaxis [SN].

Although numerous studies have shown that the Fibonacci sequence is based on planar tiling and simple rules resulting from the properties of plants, there have been no models that robustly provide the Fibonacci sequence in phyllotaxis, as far as we know. Of course, it has been mathematically proven that the Fibonacci sequence appears in the parabolic spiral associated with the golden ratio, and Golé, Dumais, and Douady have shown that the Fibonacci sequence appears in configurations that correspond to this mathematical fact. The issue at hand here is the mechanism by which the Fibonacci sequence appears robustly. In other words, research into the direct GL(2, ℤ) group action underlying the appearance of the Fibonacci sequence has not been conducted until now. This study provides a mathematical model that demonstrates a mechanism inducing the group action of GL(2, ℤ), which is embedded in a continuous system. This mechanism results in the formation of the Fibonacci sequence, saturating and producing certain Fibonacci numbers. Since this line of thinking differs from conventional research approaches, we demonstrated its mathematical feasibility as a thought experiment in this paper.

Here we comment on the relation to the observations of Zhang et al. [ZCOxx, ZE]. Their rules L *→*L + S and S*→* L change the numbers (*n*_L_, *n*_S_) of long and short gaps as (*n*_L_, *n*_S_) ↦ (*n*_L_ + *n*_S_, *n*_L_), i.e., by *G*_F_ in Subsection 4.3; thus the progression that they observed is consistent with the GL(2, ℤ) action at the level of this recursion. However, there is an essential difference between the two approaches. Zhang et al. found the phenomenon experimentally and interpreted it by discrete rules, in which the existence of *f*_*n−*1_ long gaps among *f*_*n*_ primordia and the lateral displacement toward the older neighbor are taken from the observations. The rule that a new primordium falls asymmetrically into the largest gap goes back to Church [Ch], and their model reproduces the observations by implementing such rules, with the rate of the lateral displacement as a parameter. In contrast, our model does not assume such rules. The Fibonacci sequence and its saturation emerge from a continuous model of the repulsive matter and the moving boundaries, and the composition of each circular ring, i.e., the *f*_*n−*1_ and *f*_*n−*2_ mathematical leaves coming from the two preceding circular rings, is determined by the circular rings already formed through the repulsive matter, as shown in Section 4. Moreover, in gerbera the first Fibonacci numbers appear as the number of primordia on a single expanding rim, whereas in our model they appear as the numbers of mathematical leaves on successive circular rings. We note, however, that in both cases younger elements are located inside older ones, and that the primordia are preceded by auxin maxima before their outgrowth [ZCOxx]. If the mathematical leaves are regarded as states preceding the primordia, which may form in the undifferentiated central zone where no structure has been observed, the difference between the two pictures may be smaller than it appears. Therefore, our model is not a refinement of their rules; it provides a different, continuous mechanism from which the recursion that they observed can arise.

On the other hand, Zhang et al. emphasized that their explanation is based on local interactions between neighboring primordia rather than on a divergence angle relating distant primordia [ZCOxx]. However, their notion of locality differs from ours. Our model is based on the notion of locality established in physics in the early twentieth century, i.e., the distinction between action at a distance and action through a field. If the sun suddenly disappeared, Newtonian gravity would change the motion of the earth instantaneously, whereas in the field theory the change reaches the earth only after a finite time; a field has its own dynamics, and the influence of a source is transmitted locally through it with a delay. From this viewpoint, the interactions in the previous models are mostly of the type of action at a distance, since they are determined by the present configuration of the other primordia, and they act only on the position of a new primordium, except for the contact forces. In the description of Zhang et al., each incipient primordium is positioned by a rule in relation to its previously emerged neighbors, and only the younger primordium is displaced [ZCOxx]. In the contact-pressure theories of Schwendener, Adler and Ridley [Sc, Ad, Ri], primordia interact only when they are in contact, as rigid bodies pushing each other. In the model of Smith, Kuhlemeier and Prusinkiewicz [SKP], the inhibition at a point is given explicitly as a function of its distances from the existing primordia and of their ages, which corresponds to a steady-state approximation of a diffusing inhibitor, and the angular positions of the primordia are assumed not to change over time; they themselves remarked that it is unlikely that the full inhibiting effect of a primordium is felt the instant it appears, and introduced a gradual phasing-in of the effect that depends only on the age of the primordium. Veen and Lindenmayer [VL] computed the diffusion of an inhibitor iteratively on a cellular cylinder; however, the concentration was regarded as being in a quasi-steady state between growth steps, the leaves are fixed sources of constant concentration that do not respond to the inhibitor, and the inhibitor determines only the cells where new leaves are initiated. Thus, in these models, the inhibitor does not mediate mutual interactions between primordia. In our model, the repulsive matter *ψ* is a field with its own dynamics governed by the diffusion equation. Each mathematical leaf is a source of *ψ* and, at the same time, moves and deforms according to *ψ* and its gradient on its boundary. Although the diffusion equation has no finite propagation speed, the influence of a mathematical leaf at a distance *d* grows on the time scale *d*^2^*/µ*, which is 10 for *d* = 1 with *µ* = 0.1 in Table 1 and is longer than the time intervals between the generations of mathematical leaves in our computations (about 1 to 8). In fact, *ψ* keeps changing in time and is not in a steady state, as shown in Figure 4. Hence the configuration of the mathematical leaves always responds to the field produced by their past configuration, and the delay depends on the distance naturally. As a consequence, the elder and the younger mathematical leaves interact mutually and without contact; in particular, the source of a younger mathematical leaf also affects the motion and the deformation of the elder ones. This field-mediated, retarded and mutual interaction distinguishes our model qualitatively from the previous models, and it underlies the circularization and the transitions that generate the Fibonacci sequence.

In a model where the repulsive matter follows a diffusion equation and mathematical leaves move in response to the distribution of the repulsive matter, the mathematical leaves form a circular ring that dynamically changes. We have shown that due to these dynamic changes, the group *G ∈* GL(2, ℤ) acts on mathematical leaves, robustly generating the Fibonacci sequence and saturating to produce the saturated Fibonacci sequence.

On the other hand, this model also incorporates the conventional Douady-Couder model [DC1], which depends solely on the initial arrangement of the mathematical leaves; in that case, we have shown that it is possible to construct mathematical leaf sequences consisting of numbers other than those in the Fibonacci sequence.

We have reached the following conclusion.

1. Our numerical results reproduce the characteristics of macroscopic succulent phyllotaxis well, including its parastichy. We believe that succulent phyllotaxis may obey a law similar to that of our mathematical model.
2. Although it may represent a feature of succulent phyllotaxis, we do not claim that the mathematical leaf in our model directly corresponds to leaves in a plant. The mathematical leaf in our model may serve as the center of the Voronoi decomposition of the space of a real leaf. Furthermore, it may correspond to the origin of a primordium. The confocal images of the primordium configuration in Fig.4(A) and (I) in [ZCOxx] resemble Figure 6 (c), (d), (g) if the inner mathematical leaves are ignored; the observed five primordia in [ZCOxx, Fig4 A 5] seem to have decomposed into three and two, and the eight primordia in [ZCOxx, Fig4 A 8] seem to have decomposed into five and three, as in our model. As we demonstrated above as a mathematical model, our model constructs the Fibonacci sequence and saturates to one of them. In our model, the spontaneous symmetry breaking of the lower-order cyclic group in the construction of the Fibonacci sequence results in 3-, 5- and 8-leaf cases, corresponding to cyclic groups of orders three, five and eight, respectively. This explains why these cyclic groups are chosen rather than groups of order four, six or seven, except for the case in which the arrangement is determined by the initial states as in Subsection 3.5. Our model does not require plants to know the angle of 137.5 degrees in advance, nor does it require a mysterious property of Fibonacci numbers. We consider that the hypothesis that a Fibonacci number, i.e., one of the terms of the Fibonacci sequence, is selected by planar tiling and a simple rule, without the Fibonacci sequence being constructed, might be incorrect. Despite numerous attempts to find a reason for selecting Fibonacci numbers based on their mysterious properties, the question of why they must be Fibonacci numbers remains unanswered. Clearly, the only characteristic of Fibonacci numbers is that they are members of the Fibonacci sequence, including the initial term. We believe that, even in phyllotaxis, it must appear via the Fibonacci sequence with group action.
3. In Section 4, we interpret our results by the discrete mathematical models in terms of the circular-arc diagrams as a way to show that the GL(2, ℤ) action is inherent in the continuous mathematical model. In other words, we demonstrate that a number-theoretical action lies behind our continuous model. This idea stems from Gauss’s vision of optics. As explained in the appendix, when applying the number-theoretic law to continuous nature, one must consider something inherent to his theory of optics, e.g., the complementary variables. In our model, the following three pairs are complementary: 1) the repulsive matter and mathematical leaves, 2) the covering rate and the number of leaves, and 3) the leaves belonging to two neighboring circular rings after circularization. In particular, the numbers of leaves of the two circular rings are directly acted on by the *G ∈* GL(2, ℤ) in (4.5). This action is illustrated in Figures 14 and 15. Moreover, in Subsection 4.4, we showed that the arrangements of the mathematical leaves have the same order as the parabolic spiral inside a certain radius, which reflects the number-theoretic GL(2, ℤ) action behind the parabolic spiral, and that they deviate from it outside due to the saturation of the Fibonacci sequence. By dealing with them, we arrived at this model.
4. The saturation of the Fibonacci sequence depends on several parameters in Table 1. For example, the 5-leaf and 8-leaf cases differ only in the initial source strength *q*_init_ of the mathematical leaves. Since Figure 12 (b) shows that the structure of the 5-leaf case is implicitly embedded in the 8-leaf case, this fact does not contradict the robustness of the 5-leaf and 8-leaf cases. On the other hand, the alternative 5-leaf case in Subsubsection 3.2.2 shows that the same saturated Fibonacci sequence and the same parastichy (5, 3) are obtained with a quite different parameter set. By the GL(2, ℤ) action in our model, it is expected that our model may construct larger Fibonacci numbers. The consideration in Subsection 4.4 also suggests this possibility. In fact, in the 8-leaf case, 13 parastichies connecting the mathematical leaves *i, i* + 13 and *i* + 26 begin to appear, as shown in Figure 18. Therefore, the mechanism by which our simple mathematical model constructs the Fibonacci sequence is extensible, and it may yield larger Fibonacci numbers.
5. As mentioned in Subsection 3.2.1, we show the reason why the parastichy appears in our model. It is very simple and natural. In our model, it appears as a result of the action of GL(2, ℤ). From our model’s perspective, the appearance of the parastichy (*r*_*N*_, *r*_*N−*1_) of the saturated Fibonacci sequence (*r*_*i*_)_*i*=1,2,…_ in plants should be considered circumstantial evidence that these numbers are the result of the construction of the sequence itself as we show in (4.7). In other words, such a parastichy also provides circumstantial evidence for the group action of GL(2, ℤ) as mentioned in Section 4.3.

**Figure 18.**
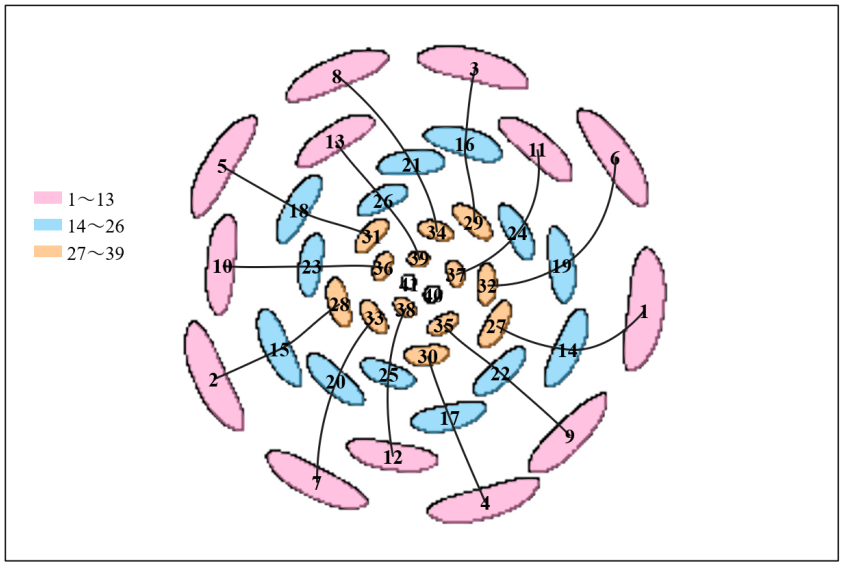
The 13-parastichies in the 8-leaf case (*t* = 360). The mathematical leaves are numbered in the order of their birth; 1–13, 14–26 and 27–39 are colored pink, blue and orange, respectively, and the curves connect *i, i* + 13 and *i* + 26.

The remaining issues are as follows:

1. It is a crucial problem whether this mathematical model is biologically applicable or not. For example, it might be possible to interpret the concentration of the repulsive matter as corresponding to the degree of depletion in auxin. However, it might be a problem that the density of the repulsive matter increases as in Figure 4. Since the likelihood is particularly high for succulent plants, more precise observational data is required besides [SN].
2. As related to the above, we assume the area outside the saturated Fibonacci numbers is the observation region, and the area inside is the central region of the plant as in [ZCOxx, ZE]. From this perspective, several mathematically interesting questions arise, such as whether spiromonostichy can be understood in this framework. As a mathematical thought experiment, we believe it is meaningful to consider these possibilities.
3. From a mathematical perspective, it is imperative to elucidate the parameter dependence in our model as a moving-boundary problem. Our numerical calculations based on the front-tracking method indicated that the model might appear relatively robust and insensitive to parameter variations. However, a detailed examination is necessary to determine the results obtained for different parameter values. As shown by the alternative 5-leaf case in Subsubsection 3.2.2, the essential mechanism is robust, whereas the arrangement in the peripheral region depends on the parameters because the present model does not include excluded-volume effects between mathematical leaves. Incorporating such effects into the model, while keeping the model simple, is also left for future work.
4. From another mathematical viewpoint, it is quite interesting to consider whether this model can be applied to larger Fibonacci numbers.

To the best of our knowledge, a model of this nature has never been previously contemplated. This study employed numerical calculations on continuous models and interpretations based on discrete mathematics to present a new direction for the problem of mathematical phyllotaxis. The prospect of novel research guided by this model is eagerly anticipated.

## 6 Appendix: gauss’s optics and GL(2, ℤ)

Gauss focused on GL(2, ℤ) in number theory and applied his knowledge to natural science, namely optics. Since Gauss’s vision has influenced this study of phyllotaxis, we provide a brief overview of his work.

An optical system is a system defined by a one-dimensional Euclidean space E^1^, known as the optical axis *z*, as shown in Figure 19 (a). An optical system is represented as

**Figure 19.**
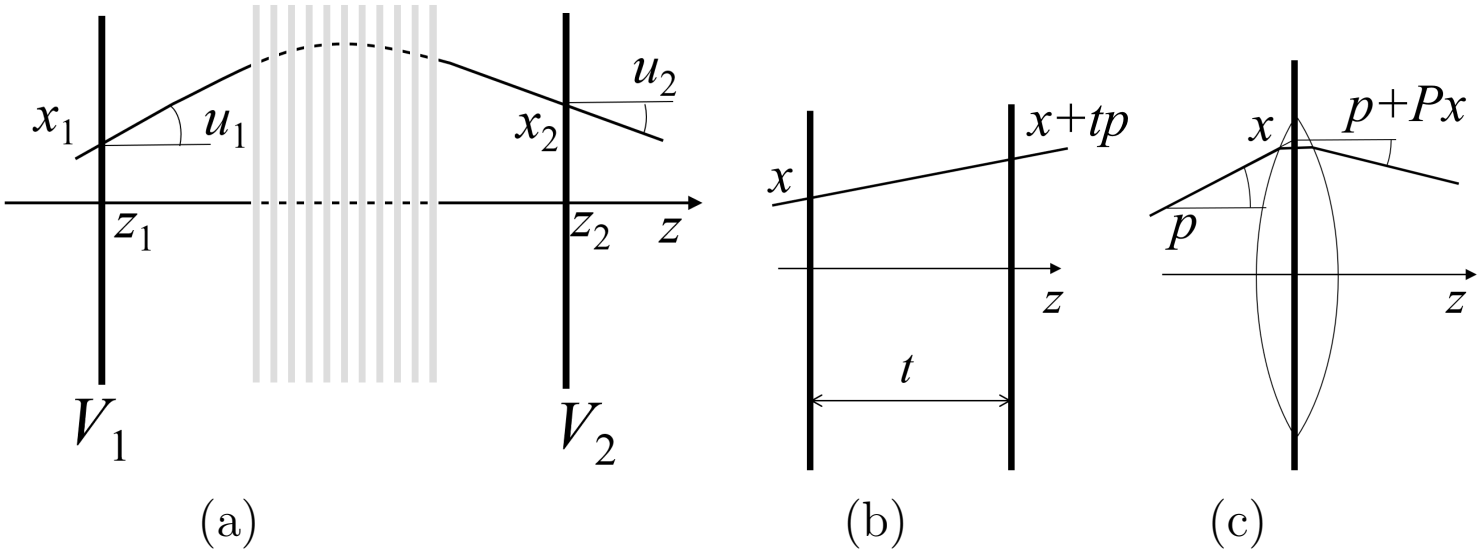
Gaussian optics

*V×* E^1^, where *V* is the space perpendicular to the optical axis (such as the input region *V*_1_ or the output screen *V*_2_) and E^1^ is the optical axis. The optical axis is characterized by the surjection *π* : *V ×* E^1^ *→*E^1^, ((*x, z*) ↦*z*), which is known as the fiber structure in mathematics. We handle the case where *V*_*i*_ = ℝ (*i* = 1, 2). For a refractive index *n* and *x*_*i*_ *∈ V*_*i*_, we introduce *p*_*i*_ = *nu*_*i*_*∈* ℝ using the angle *u*_*i*_ = *dx*_*i*_*/dz* between the ray and the optical axis, and the vectors

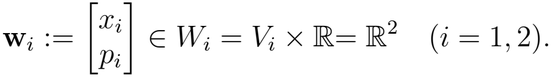

*W*_*i*_ corresponds to the phase space in mechanics if we interpret *z* as the absolute time axis *t*, and is a prototype of a symplectic space.

In a Gaussian optical system, which is a linear (paraxial) optical system, we assume that the following approximation holds:

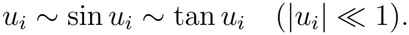

As shown below, Gauss, the director of an observatory, presented a method for designing optical systems, such as telescopes, based on 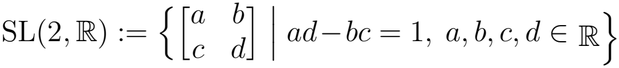.

In a one-dimensional linear optical system, an element *G* of SL(2, ℝ) acts on the optical state *W*_1_ and projects it onto *W*_2_,

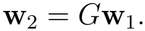

This is the claim made in Gauss’s 1840 paper [G2].

We should consider the following two elements, which are generators of SL(2, ℝ):

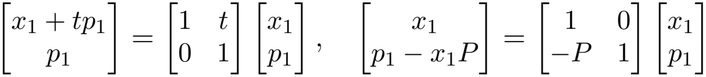

The former corresponds to Figure 19 (b) and represents a translation in which the value of *x* increases by *tp*_1_ for the distance *t* between optical units along the optical axis, depending on the slope *p*_1_; the latter corresponds to Figure 19 (c) and represents the function of a lens (precisely speaking the surface of the lens) in which the value of the slope *p*_1_ decreases by *Px*_1_ depending on the distance *x*_1_ from the optical axis. This *P* is called the power of the lens.

We define these sets by

1. 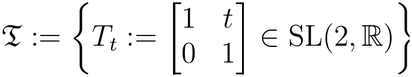 and
2. 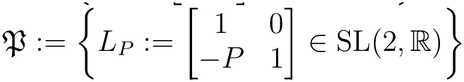

Then, it is immediately clear that 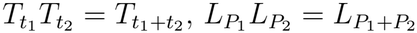 .

It is also known that SL(2, ℝ) is generated by 𝔗 and 𝔓. Gauss understood this fact from his research in number theory. In the context of Gaussian optics, this corresponds to the fact that any optical system can be constructed based on “the position of the lens and its power.”

Since the concept of matrices had not yet been developed, Gauss defined an optical system in which the gap and the lens are alternately determined from the incident-light side,

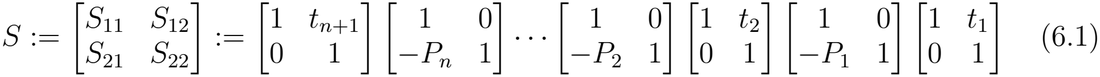

which was expressed using Gaussian brackets [, ]. Gaussian brackets [, ] are defined such that [] = 1, [*a*_1_] = *a*_1_, [*a*_1_, *a*_2_] = *a*_1_*a*_2_ + 1, and

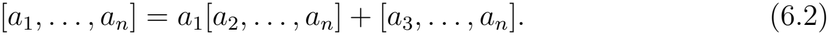

Gauss introduced Gaussian brackets in Article 27 of his 1801 book on arithmetic [G1] as a method for solving the indeterminate equation *ax* = *by ±* 1. Gauss recognized the role of GL(2, ℤ) underlying Euclid’s algorithm. In fact, the Gaussian brackets express Euclid’s algorithm as in (6.2).

Each component *S*_*ij*_ of *S* in (6.1) is defined as

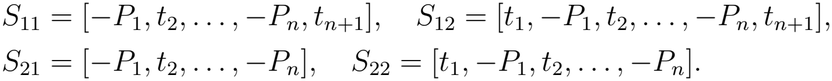

In [G2], this was presented in this form. There, Gauss stated that the Gaussian brackets [] are derived from Euler’s method.

Gauss understood the action of SL(2, ℝ) as an arithmetic structure through quadratic fields and continued fractions, and then applied it to optical systems.

It is known that the optical system is the prototype of Hamiltonian mechanics and symplectic geometry [GS].

Gauss considered that the complementary variables in optics (corresponding to position and velocity in mechanics) correspond to the quotients and remainders in the Euclidean algorithm. He recognized this correspondence by the Gaussian bracket or the GL(2, ℤ).

When we apply the arithmetic property to the phenomena in nature, Gauss’s vision is crucial. We consider that the lack of such a view has left a mysterious problem in the long term. From this viewpoint, we considered what the complementary variables are in phyllotaxis from a mathematical perspective, and arrived at our model. As mentioned in Section 5, the following three pairs are complementary in our model: 1) the repulsive matter and mathematical leaves, 2) the covering rate and the number of leaves, and 3) the leaves belonging to two neighboring circular rings after circularization. Through these complementary values, we could define the action of GL(2, ℤ) to obtain the Fibonacci sequence. We believe that we could not have reached our model without Gauss’s vision.

## Code availability

The source code of the simulator Succulent (version 0.1.0.0), including the input files of the five cases in this paper, is openly available under the GNU General Public License (version 3 or later) at Zenodo, https://doi.org/10.5281/zenodo.24625836, and at GitHub, https://github.com/sh-matsutani/Succulent.

## Acknowledgments

The third author (S.M.) expresses his deep gratitude to the late Dr. Akira Asai, who taught him object-oriented and generic programming for modern mathematical computations of physical systems. This work was partly supported by the MEXT Promotion of Distinctive Joint Research Center Program JPMXP0723833165 and the Osaka Metropolitan University Strategic Research Promotion Project (Development of International Research Hubs), through the workshops “Geometry and Algebra in the Biological Sciences” (September 11–12, 2025; No. 25-02) and “Geometry and Algebra in the Bio-sciences II” (August 25–26, 2026; No. 26-02). The authors are grateful to the participants of these workshops held at the Osaka Central Advanced Mathematical Institute (OCAMI), in particular Professor Masato Okado and Professor Inasa Nakamura, for valuable discussions. This work was also supported by JSPS KAKENHI Grant Numbers JP21K03289 and JP26K06824 (S.M.), JP24K06838 (Y.Y.), JP25H01485 (Y.K.), JP23H04475 (H.I.), and JP25K07140, JP25K00212 and JP25K01197 (S.O.). The authors would like to acknowledge the use of Maple (Maplesoft, a division of Waterloo Maple Inc.) for generating some of the figures in this paper.

## Declaration of generative AI and AI-Assisted technologies in the writing process

During the preparation of this work the authors used Claude (Anthropic) to assist in translating the authors’ drafts into English, in language editing, in checking the manuscript, and in preparing editable PowerPoint overlays (coloring of the mathematical leaves and curves of the parastichies) on the unmodified output images of the numerical simulator for some of the figures. Claude was also used to review the source code of the simulator; the review identified that the test of whether a point lies inside or outside a polygon was valid only for convex polygons, and that the grids for the gradient were shifted by half a cell, and both were corrected. In addition, Claude made minor modifications of the source code, such as the implementation of the time dependence of the source strength, which amount to a few percent of the source code. After using this tool, the authors reviewed, edited and verified all content and take full responsibility for the content of the publication.

